# *BRPF1* haploinsufficiency disrupts Wnt signaling during human neurodevelopment

**DOI:** 10.64898/2026.12.22.775853

**Authors:** Maneesha Thaker, Bethany Chow, Erika Li, Michael Sigfrid S. Reyes, Bianca Russell, David Dawson, Valerie A. Arboleda

**Affiliations:** Department of Pathology and Laboratory Medicine, David Geffen School of Medicine, UCLA, Los Angeles, CA, USA; Department of Human Genetics, David Geffen School of Medicine, UCLA, Los Angeles, CA, USA; Department of Computational Medicine, David Geffen School of Medicine, UCLA, Los Angeles, CA, USA; Medical Scientist Training Program, David Geffen School of Medicine, UCLA, Los Angeles, CA, USA; Department of Molecular and Medical Pharmacology, David Geffen School of Medicine, UCLA, Los Angeles, CA, USA; College of Medicine, University of the Philippines Manila, Philippines; Molecular Biology Institute, University of California, Los Angeles, Los Angeles, CA, USA; Department of Molecular, Cell, and Developmental Biology, University of California, Los Angeles, Los Angeles, CA, USA; Jonsson Comprehensive Cancer Center, University of California Los Angeles, Los Angeles, CA, USA

**Keywords:** BRPF1, Wnt signaling, IDDDFP, chromatinopathies, intellectual disability, rare disease, gene dosage, multi-omics, induced pluripotent stem cells, neural morphogenesis

## Abstract

Germline pathogenic variants in *BRPF1*, a scaffolding subunit of the KAT6A lysine acetyltransferase complex, cause Intellectual Developmental Disorder with Dysmorphic Facies and Ptosis (IDDDFP), a rare chromatinopathy characterized by intellectual disability, language delay, and craniofacial dysmorphism. The molecular mechanisms linking *BRPF1* haploinsufficiency to disrupted neurodevelopment remain poorly understood. We engineered the first isogenic human induced pluripotent stem cell (hiPSC) panel harboring five endogenous pathogenic *BRPF1* variants, including two previously unreported variants. Variant lines exhibited dosage-dependent loss of *BRPF1* transcript and protein through nonsense-mediated decay. Integration of transcriptomic and chromatin profiling identified dosage-dependent loss of BRPF1 occupancy at Wnt pathway gene promoters, accompanied by an increase in gene expression in hiPSCs. During directed neural induction, *BRPF1* heterozygous embryoid bodies failed to undergo radial outgrowth despite broadly preserved neural cell-type composition. Single-cell RNA sequencing identified pathway-wide dysregulation of Wnt genes and complete loss of predicted canonical Wnt-mediated intercellular communication. Across clusters, *WLS*, a chaperone required for Wnt ligand secretion, was consistently downregulated with a corresponding reduction in WLS protein abundance. Pharmacologic activation of canonical Wnt signaling downstream of ligand secretion partially restored radial outgrowth in heterozygous embryoid bodies. Together, these findings link BRPF1-dependent chromatin regulation to Wnt-mediated intercellular signaling and establish a rationale for Wnt pathway modulation in IDDDFP.

## INTRODUCTION

Chromatinopathies are a class of rare developmental disorders caused by pathogenic variants in genes that regulate chromatin state and gene expression^1^. Many chromatinopathies are associated with intellectual disability and other neurodevelopmental features, underscoring the importance of epigenetic regulation during human development. Intellectual Developmental Disorder with Dysmorphic Facies and Ptosis (IDDDFP, OMIM# 617333) is a rare chromatinopathy caused by pathogenic variants in *BRPF1* (Bromodomain and PHD Finger Containing 1) and initially reported in 2017^2,3^. Like many chromatinopathies, the mechanisms linking disruption of chromatin regulation to developmental phenotypes remains poorly defined, particularly for disorders with limited patient numbers and few patient-derived samples.

BRPF1 is an epigenetic reader within the KAT6A and KAT6B lysine acetyltransferase complexes^4^. BRPF1 acts as a scaffolding protein, bridging KAT6A or KAT6B to the accessory proteins ING5 and MEAF6 and stabilizing complex activity^4,5^. BRPF1 has specialized domains that facilitate its reader activity: a PZP domain, bromodomain, and PWWP domain, which allow binding to the H3 tail and DNA, acetylated lysine residues, and H3K36me3, respectively^4^. KAT6A requires BRPF1 for efficient acetylation of H3K23^6–8^. While H3K23ac is an abundant histone post-translational modification, it is not a well characterized mark. However, the KAT6-BRPF1 complex is critical for early development and regulates embryonic patterning, hematopoietic stem cell development, and cell cycle regulation^9–12^. For example, loss of *Kat6a* impairs synaptic plasticity and memory through downregulation of *Rspo2*, a Wnt pathway activator, in hippocampal CA3 neurons^9^.

Germline pathogenic variants in multiple genes within the KAT6 complex, including *KAT6A, KAT6B* and *BRPF1*, result in rare autosomal dominant developmental syndromes: Arboleda-Tham syndrome (ARTHS, OMIM# 616268); Say-Barber-Biesecker-Young-Simpson Syndrome (SBBYS, OMIM# 603736) and Genitopatellar Syndrome (OMIM# 606170); and IDDDFP, respectively^2,3,13–16^. These syndromes have overlapping clinical features such as intellectual disability, language delay, and craniofacial dysmorphism, consistent with their shared complex membership.

IDDDFP remains one of the least characterized disorders, with fewer than 100 reported individuals and no established genotype-phenotype correlation^2,3,6,17–28^. The majority of pathogenic variants in IDDDFP are heterozygous, protein-truncating variants predicted to undergo nonsense-mediated decay (NMD)^29,30^. The molecular mechanism linking *BRPF1* haploinsufficiency to altered gene regulation and neurodevelopment remains poorly understood. However, dysregulation of Wnt signaling is a plausible point of convergence for neurodevelopmental phenotypes across chromatinopathies, given the pathway’s defined roles in cellular morphogenesis, differentiation, and migration during neurodevelopment^9,31–35^.

Existing models, including animal systems and overexpression-based cell assays, have provided important insights but may not capture the effects of endogenous pathogenic variant dosage in human developmental contexts. In zebrafish, *brpf1* homozygous protein-truncating variants decrease anterior *hox* gene expression, resulting in dysregulated pharyngeal arch development and skeletal abnormalities^36^. In mice, homozygous global *Brpf1* knockout is embryonic lethal at E9.5, while heterozygous knockout mice are indistinguishable from wild-type^37^. Forebrain-specific *Brpf1* homozygous knockout mice show early postnatal lethality, delayed growth, altered cortical lamination, partial agenesis of the corpus callosum, and hypoplasia of the dentate gyrus of the hippocampus^38,39^. Notably, heterozygous conditional loss of *Brpf1* in the dorsal telencephalon results in impaired learning and memory in mice^40^. Overexpression studies in HEK293 and HeLa cells have shown that *BRPF1* variants disrupt complex assembly and reduce H3K23ac, but these studies do not recapitulate endogenous haploinsufficiency in human neural cell types^2,3^. H3K23ac has been shown to be reduced in patient-derived fibroblasts and lymphoblastoid cells carrying *BRPF1* variants^3^.

In this study, we CRISPR-engineered isogenic human induced pluripotent stem cell (hiPSC) models with pathogenic variants in *BRPF1*, including previously unreported variants identified in individuals with IDDDFP. While *BRPF1* variant hiPSCs retained pluripotency, they exhibited dosage-dependent loss of *BRPF1* transcript and protein abundance consistent with nonsense-mediated decay. Integrated RNA-seq and ChIP-seq analyses identified dosage-dependent loss of BRPF1 chromatin occupancy at Wnt pathway gene promoters accompanied by altered gene expression. We modeled neural induction through embryoid bodies and found that *BRPF1* heterozygous cells failed to undergo radial outgrowth despite broadly preserved cell-type composition. Single cell RNA-seq confirmed pathway-wide Wnt disruption, including ligands, co-receptors, and Wnt-responsive transcription factors. Most striking was the downregulation of *WLS* (Wnt Ligand Secretion Mediator), a chaperone required for Wnt ligand trafficking and secretion, across cell types, accompanied by reduced WLS protein abundance and loss of predicted canonical intercellular Wnt communication. Pharmacological activation of downstream canonical Wnt signaling was sufficient to partially restore radial outgrowth. Together, these findings establish BRPF1 as a regulator of Wnt pathway gene expression and nominate Wnt signaling as a therapeutically relevant pathway in IDDDFP.

## RESULTS

### Development of isogenic *BRPF1* variant hiPSC lines

We first developed a cellular model that could recapitulate early developmental processes in a human cell line. We identified five pathogenic variants in *BRPF1* to model, based on a cohort of individuals with IDDDFP and the published literature: p.Q302*, p.R568Efs*3, p.Y713*, p.C998Afs*73, and p.R1100* (Table 1). Each variant results in a premature termination codon (PTC), consistent with the majority of IDDDFP variants. The five variants modeled span the *BRPF1* coding sequence (Figure 1A).

**Figure 1.**
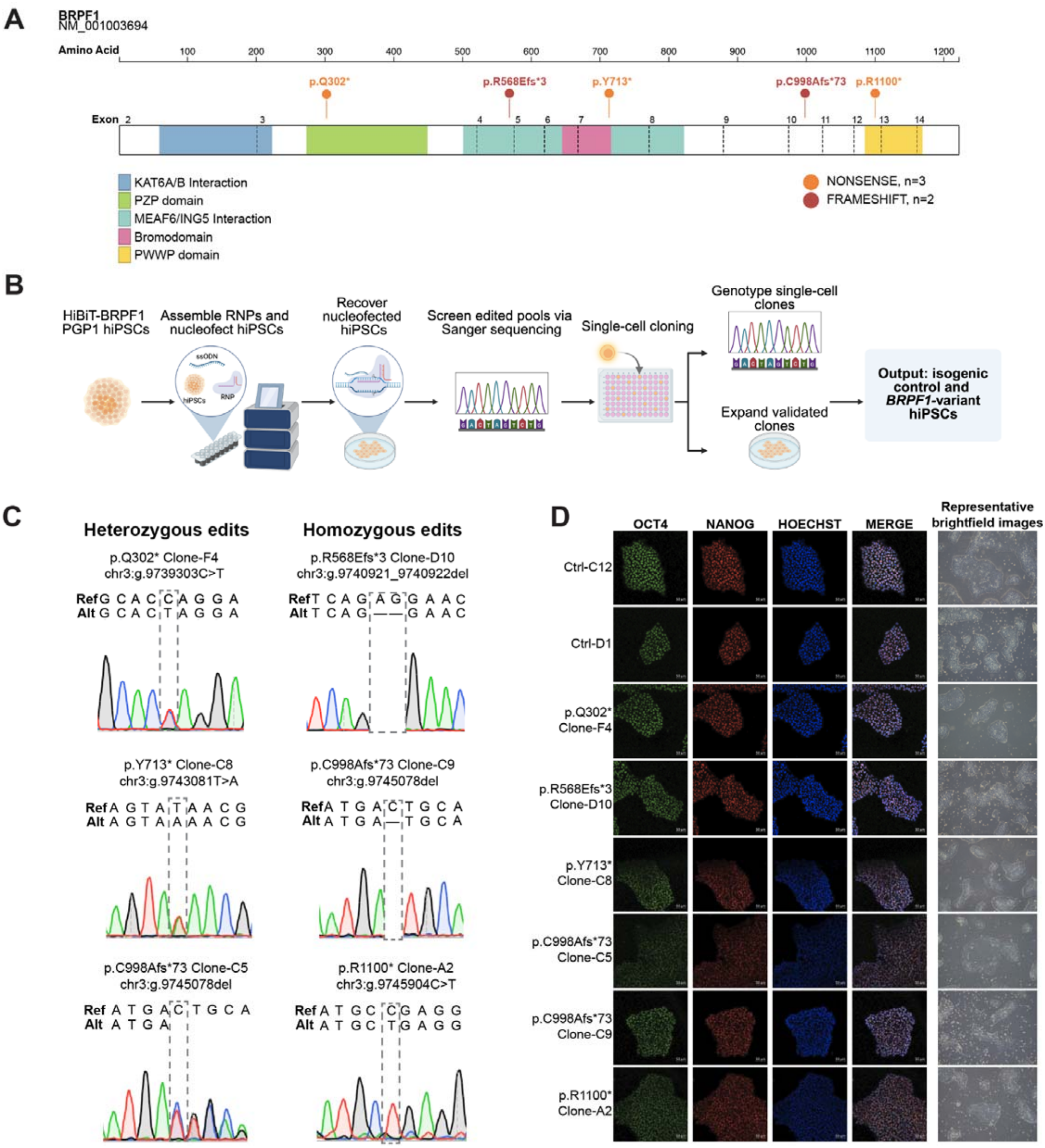
Generation and validation of isogenic *BRPF1* variant hiPSC models. **(A)** Lollipop plot depicting the variants modeled (n=5), with three nonsense (orange) and two frameshift (red) variants, which all result in a premature termination codon. Variants are shown along the BRPF1 protein, with annotated protein domains and exon boundaries. Protein domain annotations are derived from UniProt. **(B)** Workflow for generating pathogenic *BRPF1* variants using HDR-mediated CRISPR-Cas9 genome editing in HiBiT-BRPF1 tagged PGP1 hiPSCs. **(C)** Representative Sanger sequencing traces from validated single cell clones with pathogenic variants in *BRPF1*. Traces are shown for both homozygous and heterozygous clones, with the edited nucleotide(s) indicated by a grey dashed box. Genomic coordinates follow HGVS nomenclature on GRCh38, where chr3 refers to NC_000003.12. **(D)** Representative immunofluorescence images of clonal controls, heterozygous, and homozygous *BRPF1* variant hiPSCs confirming expression of the pluripotency markers OCT4 and NANOG. Nuclei were counterstained with Hoechst. Immunofluorescence for all edited clones and clonal controls is shown in Figure S2B. Scale bar, 50 µm. Representative brightfield images of each clone are shown to the right.

**Table 1.** Summary of pathogenic *BRPF1* variants and isogenic hiPSC clones generated in this study.

| ***BRPF1*** **Genomic Coordinates GRCh38 (NC_000003.12)** | **Protein Variant** | **Variant Class** | **Source** | **Clone Zygosity** | **N (Clones)** |
|---|---|---|---|---|---|
| chr3:g.9739303C>T | p.Q302* | Nonsense | ClinVar | Heterozygous | 2 |
| chr3:g.9740921_9740922delAG | p.R568Efs*3 | Frameshift | Morison et al., 2024 | Homozygous | 2 |
| chr3:g.9743081T>A | p.Y713* | Nonsense | This study | Heterozygous | 2 |
| chr3:g.9745078del | p.C998Afs*73 | Frameshift | This study | Heterozygous,<br>Homozygous | 2<br>1 |
| chr3:g.9745904C>T | p.R1100* | Nonsense | Yan et al., 2017 | Homozygous | 2 |

Two of these variants have not been reported in the literature before: p.Y713* and p.C998Afs*73. The variant p.Y713* was identified in a female patient presenting with intellectual disability, global developmental delay, feeding difficulties, seizures, bilateral ptosis, hypotonia, ADHD, anxiety, bipolar affective disorder, and depression. The variant p.C998Afs*73 was identified in a male patient with intellectual disability, global developmental delay, speech delay, autism spectrum disorder, social and communication difficulties, and anxiety.

We used an N-terminal HiBiT-BRPF1 PGP1 hiPSC line as the parental line for genome editing, where HiBiT serves as a surrogate for BRPF1 protein expression (Figure 1B). We first confirmed HiBiT knock-in by Sanger sequencing and western blotting, and verified that the HiBiT-BRPF1 PGP1 line maintained pluripotency compared to the unedited wild-type PGP1 line (Figure S1). To engineer lines with endogenous variants, we used homology-directed repair (HDR) mediated CRISPR-Cas9 editing followed by single cell cloning to isolate clonal lines with the desired edits in *BRPF1* (Figure 1B). Clones were screened by Sanger sequencing (Figure 1C, Figure S2A) to confirm the variant and establish zygosity (Table 1).

Heterozygous clones were generated for three variants—p.Q302*, p.Y713*, p.C998Afs*73— and homozygous clones were generated for three variants—p.R568Efs*3, p.C998Afs*73, and p.R1100*. Of these, p.C998Afs*73 was the only variant for which both heterozygous and homozygous clones were isolated. All clones retained expression of the pluripotency markers OCT4 and NANOG, suggesting *BRPF1* variants do not significantly alter pluripotency (Figure 1D, Figure S2B). Heterozygous lines were morphologically comparable to controls, whereas two of the three homozygous lines showed subtle morphological differences, including less defined colony edges and reduced cell packing (Figure 1D). Finally, growth rates were comparable across clones (Figure S2C).

### Pathogenic *BRPF1* variants result in haploinsufficiency

We next assessed whether transcripts harboring *BRPF1* pathogenic variants undergo nonsense-mediated decay, which would result in haploinsufficiency. To assess the effects of pathogenic *BRPF1* variants on BRPF1 protein expression, we extracted whole cell lysates from the established cell line panel and probed for HiBiT using an antibody-free detection method (Figure 2A). We observed that full-length BRPF1 protein decreased in a dosage-dependent manner, with heterozygous lines losing approximately 50% of BRPF1 protein, and homozygous lines demonstrating a near-complete loss of full-length BRPF1 compared to controls, consistent with haploinsufficiency (Figure 2B). Interestingly, in the homozygous lines p.R568Efs*3 and p.R1100*, we observed faint bands at the predicted molecular weights of the truncated products at 64 kDa and 124 kDa, respectively, suggesting incomplete NMD.

**Figure 2.**
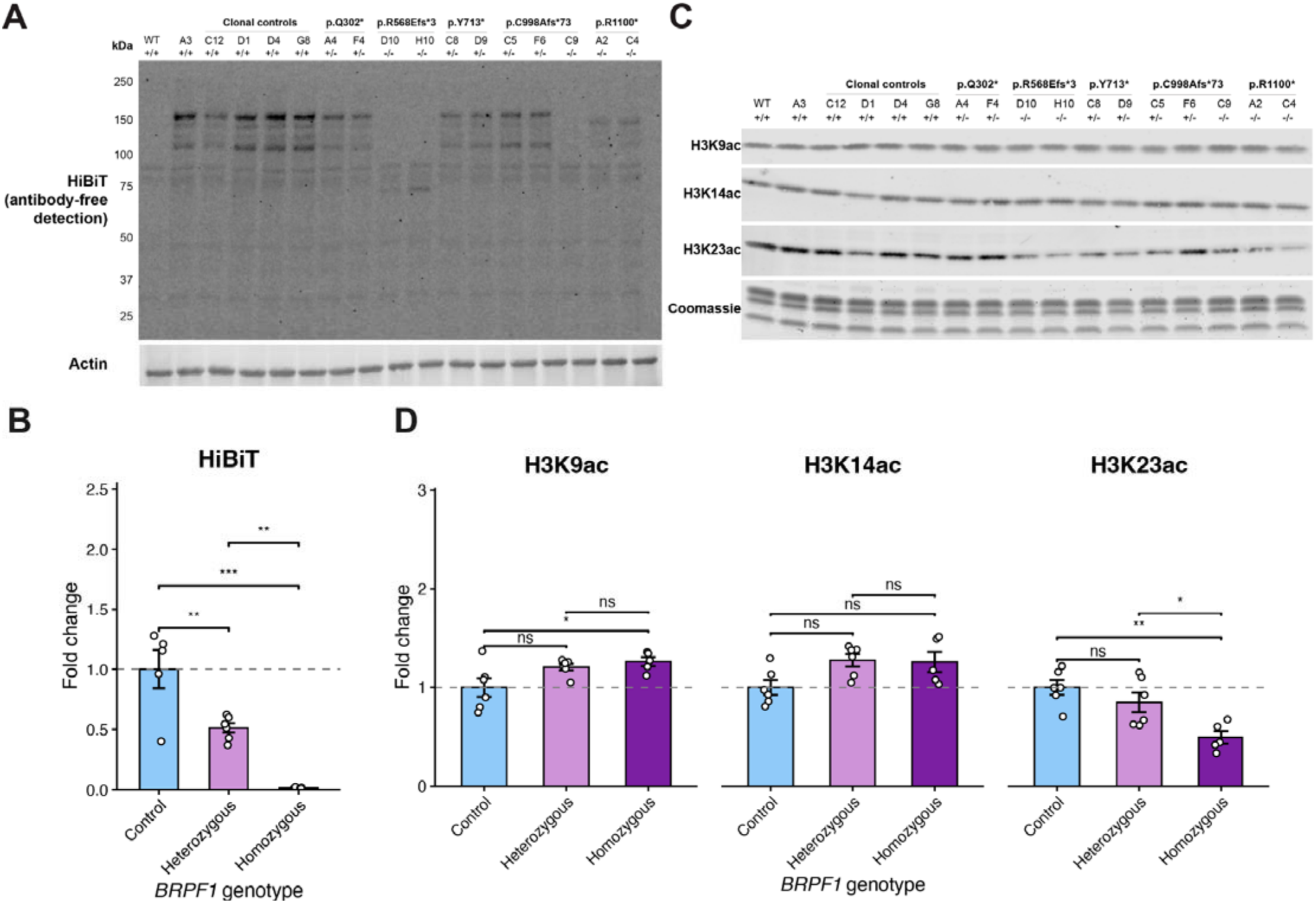
*BRPF1* variants result in haploinsufficiency and a decrease in H3K23ac. **(A)** HiBiT-BRPF1 protein expression for parental, clonal control, and *BRPF1*-edited hiPSC lines. The WT PGP1 line does not contain a HiBiT tag and serves as a negative control. Control (n=6), heterozygous (n=6), and homozygous (n=5) *BRPF1* genotypes are denoted by +/+, +/-, and -/-, respectively. *BRPF1* variant lines are grouped by variant. Actin serves as a loading control. **(B)** Quantification of the western blot shown in 2A normalized to Actin, using the band at 150 kDa to quantify full-length BRPF1 signal intensity. Samples are grouped by *BRPF1* genotype. Statistical comparisons were performed using a one-way ANOVA with Tukey’s post-hoc test (control vs. heterozygous, p=0.005; control vs. homozygous, p<0.001; heterozygous vs. homozygous, p=0.004). **(C)** Histone H3 lysine 9, 14, and 23 acetylation within control and *BRPF1* variant hiPSCs in acid-extracted histones. Coomassie stained histones serve as a loading control. **(D)** Quantification of the western blot shown in 2C normalized to the Coomassie stained H4 band. Statistical comparisons were performed using the one-way ANOVA with Tukey’s post-hoc test (H3K9ac: control vs. heterozygous, p=0.0899; control vs. homozygous, p=0.0371; heterozygous vs. homozygous, p=0.828. H3K14ac: control vs. heterozygous, p=0.0576; control vs. homozygous, p=0.0943; heterozygous vs. homozygous, p=0.987. H3K23ac: control vs. heterozygous, p=0.401; control vs. homozygous, p=0.00222; heterozygous vs. homozygous, p=0.0257.)

To evaluate whether the transcripts harboring PTCs undergo NMD, we quantified the number of reads assigned to the reference and variant alleles at each variant position from RNA-seq data (Figure S3A). The variant allele represented 100% of the reads at the variant site in the homozygous lines and less than 50% of reads within the heterozygous lines. As an example, in lines with the variant p.C998Afs*73, which has both heterozygous and homozygous clones, the variant allele comprised 25% and 41% of the total reads in the heterozygous clones C5 and F6, respectively, and 100% of the total reads in the homozygous clone C9 (Figure S3A). The reduced abundance of variant transcripts and the absence of detectable truncated BRPF1 protein products in the heterozygous lines support NMD of transcripts containing PTCs (Figure 2A, Figure S3A).

Because the KAT6-BRPF1 complex regulates the acetylation of histone H3 at lysines 9, 14, and 23, we assessed whether these variants resulted in a decrease in histone acetylation (Figure 2C). H3K23ac was significantly reduced in the homozygous lines (Figure 2D). Quantification of the blots showed that homozygous lines retained approximately 50% of control H3K23ac levels (p=0.002), whereas heterozygous lines retained approximately 85% (p=0.401). In contrast, H3K9ac and H3K14ac were not reduced and showed a modest increase relative to controls (H3K9ac homozygous comparison, p=0.0371, all others n.s.). These data support that *BRPF1* variants have the strongest effect on H3K23ac.

### BRPF1 regulates developmental gene expression in hiPSCs

We performed RNA-seq on the panel of isogenic control lines, *BRPF1* variant heterozygous and homozygous lines to assess how *BRPF1* variants alter the transcriptome in hiPSCs (Table S1). Principal component analysis (PCA) separated samples by genotype along PC1, with heterozygous samples clustering between control and homozygous groups (Figure 3A). Next, we assessed gene expression for KAT6-BRPF1 complex-specific genes using normalized read counts (Figure 3B). *BRPF1* expression decreased in a stepwise manner across control, heterozygous, and homozygous lines. Interestingly, *KAT6A* expression increased slightly across the three genotypes (p-adj=0.00323, Figure 3B). One potential explanation is that other BRPF1 paralogs may increase to compensate for *BRPF1* loss, however normalized read count plots for BRPF1 paralogs as well as other binding partners did not identify significant changes between groups (Figure S4A).

**Figure 3:**
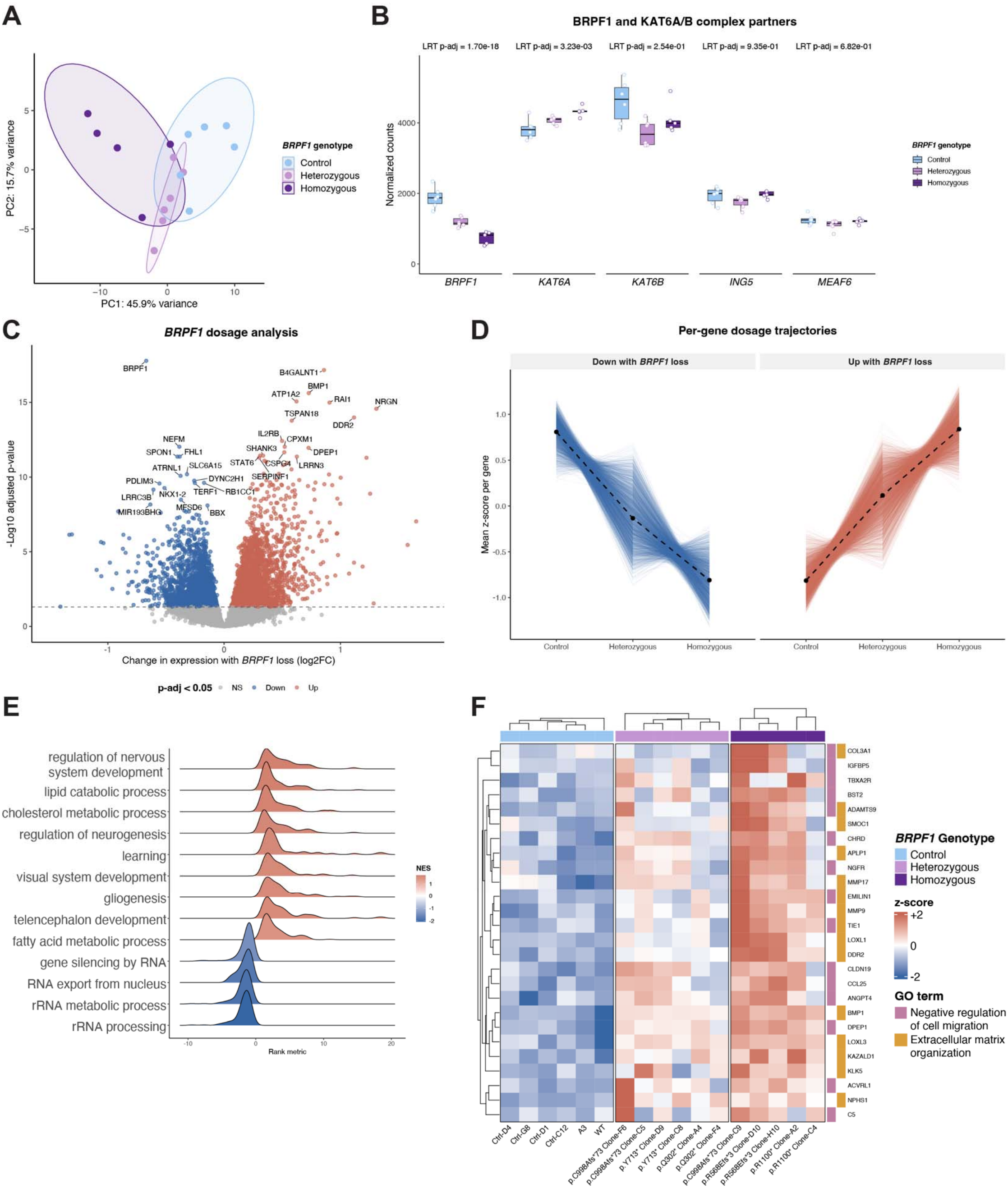
*BRPF1* loss drives dosage dependent transcriptional dysregulation in hiPSCs. **(A)** Principal component analysis across *BRPF1* control (n=6, blue), heterozygous (n=6, lilac), and homozygous cell lines (n=5, purple). Cell lines separate along PC1 and PC2 (45.9% and 15.7% variance, respectively). Shaded areas depict 87% normal data ellipses for each genotype. **(B)** Normalized RNA-seq read count box plots for cell lines grouped by *BRPF1* genotype for the KAT6-BRPF1 family complex members. P-adj values are derived from the DESeq2 likelihood ratio test (LRT) to assess dosage-dependent gene expression. **(C)** Volcano plot of *BRPF1* dosage-dependent gene expression. The x-axis represents the log2 fold-change with *BRPF1* loss. The y-axis represents the -log10 adjusted p-value. Genes that pass the significance threshold of p-adj<0.05 are colored by direction (blue, 2134 genes downregulated with *BRPF1* loss; red, 2710 genes upregulated with *BRPF1* loss). **(D)** Per-gene expression trajectories for differentially expressed genes (DEGs), with downregulated genes on the left panel and upregulated genes on the right panel. Each red or blue line represents a single gene’s scaled z-score averaged across samples within a genotype. The black dashed line represents the mean trajectory across the gene set. **(E)** Gene Set Enrichment Analysis (GSEA) ridgeplot shown for curated biological processes. GSEA was performed on ranked, expressed genes within the dataset, and ridgeplots are shaded by the normalized enrichment score (NES). **(F)** Heatmap of z-score normalized expression for representative genes from GO terms enriched among upregulated DEGs with *BRPF1* loss. Columns are grouped by *BRPF1* genotype (supervised); samples within each genotype and all genes are hierarchically clustered (unsupervised). Row annotation bars indicate which GO terms each gene contributes to.

To identify *BRPF1* dosage-sensitive genes, we used the likelihood-ratio test (LRT) in DESeq2 to assess differential expression associated with decreasing functional *BRPF1* allele dosage. We identified 4844 differentially expressed genes (DEGs) (p-adj<0.05), with 2134 downregulated and 2710 upregulated (Figure 3C, Table S2). To visualize the dosage response across the DEGs, we plotted the z-scored expression per DEG in control, heterozygous, and homozygous samples, suggesting that expression changes monotonically with *BRPF1* dosage (Figure 3D). To assess whether this response was linear, we plotted the Wald log2FC for each LRT-defined DEG in heterozygous vs. homozygous samples relative to controls (Figure S4B). Under a linear dosage model, heterozygous effects would be half of homozygous effects (slope=0.5). In our dataset, we observed a slope of 0.32 for downregulated DEGs and 0.38 for upregulated DEGs. The similar magnitude of slopes suggests similar dosage sensitivity in both down and upregulated DEGs. Further, these data indicate there is a dosage-dependent response, but one that is sub-linear.

Gene set enrichment analysis (GSEA) on the full ranked list of all annotated, expressed genes identified terms with positive and negative normalized enrichment scores (NES, Figure 3E). Terms with a positive enrichment score included regulation of nervous system development, regulation of neurogenesis, learning, and visual system development. Notably, we also observed terms associated with cholesterol and lipid metabolism. Terms with a negative enrichment score included rRNA processing.

To complement the GSEA, we performed Gene Ontology Biological Process (GO:BP) over-representation analysis (ORA) separately on upregulated and downregulated DEGs (p-adj<0.05; Figure S4C, S4D). Among the enriched terms were extracellular matrix organization and negative regulation of cell migration. Visualized as a heatmap with samples grouped by genotype, representative genes from these terms showed graded expression across *BRPF1* genotypes at single-sample resolution (Figure 3F). Taken together, these findings suggest that *BRPF1* haploinsufficiency results in a molecular vulnerability at the pluripotent stage prior to differentiation.

### BRPF1 chromatin occupancy is dosage dependent

To map BRPF1 chromatin occupancy and how it changes with *BRPF1* dosage, we performed ChIP-seq across control, heterozygous, and homozygous hiPSC lines (Table S1). Samples showed a clear separation by genotype on PC1, indicating genotype is a major driver of BRPF1 occupancy (Figure 4A). Next, we used the DESeq2 LRT to identify the relationship between *BRPF1* dosage and occupancy across the genome. This analysis identified 7026 dosage-sensitive BRPF1 peaks. Of these, 5975 showed reduced BRPF1 binding with *BRPF1* loss (Figure 4B, Table S3). The majority of BRPF1 binding-loss peaks were associated with gene promoters (approximately 95%, Figure 4C). Transcription start site (TSS) profile plots, which represent BRPF1 binding across gene promoters, confirmed a stepwise reduction in BRPF1 occupancy at dosage-sensitive loci (Figure 4D, left). We performed Gene Ontology analysis on genes with dosage-sensitive BRPF1 peaks at their promoters. Enriched biological processes included chromatin organization, translation, and response to TGF-beta (Figure S5A).

**Figure 4:**
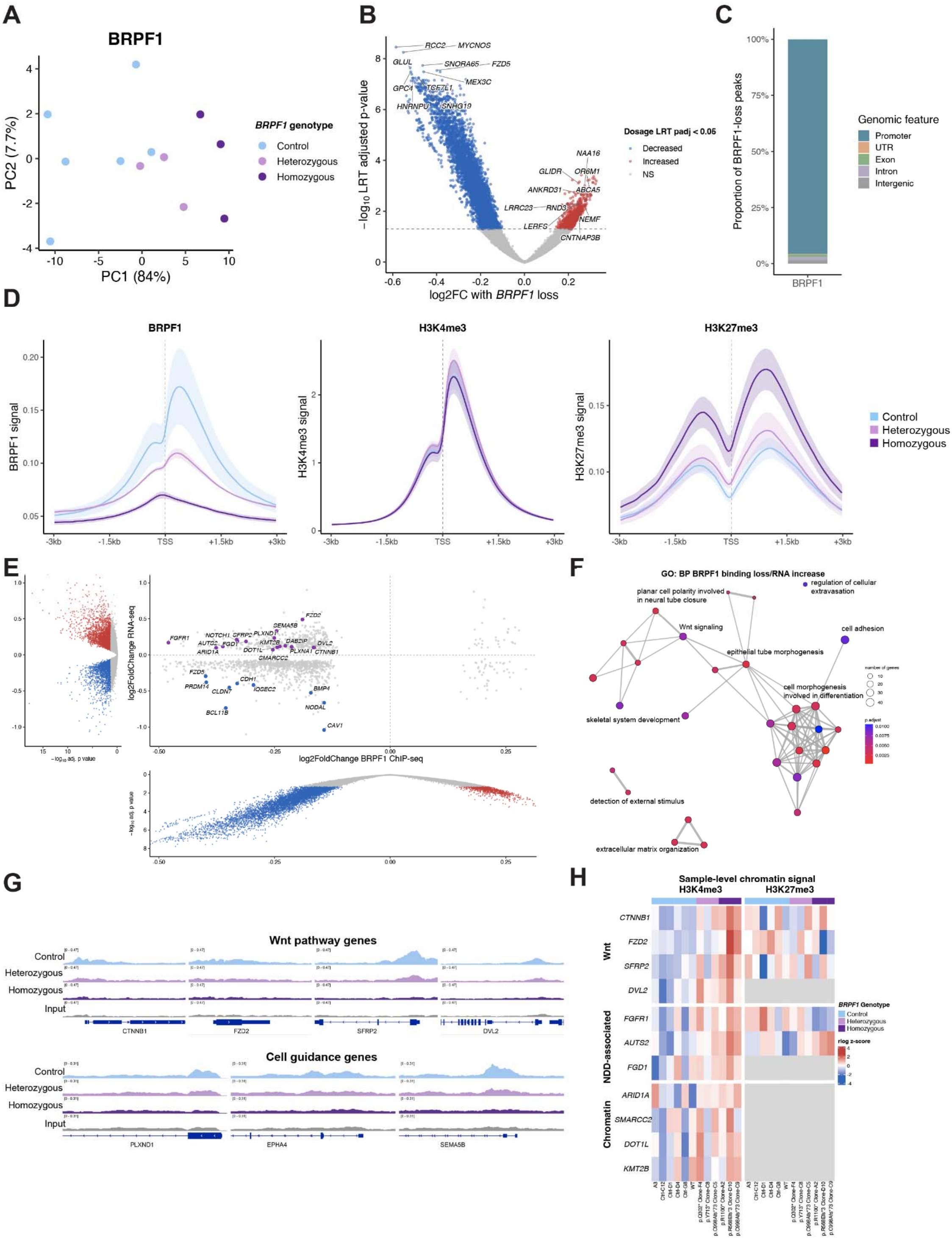
*BRPF1* haploinsufficiency disrupts chromatin occupancy and transcriptional regulation at developmental gene promoters. **(A)** Principal component analysis across *BRPF1* control (n=6, blue), heterozygous (n=3, lilac), and homozygous hiPSCs (n=3, purple). Cell lines separate by genotype along PC1 (84%). **(B)** Volcano plot of *BRPF1* dosage-sensitive peaks. The x-axis represents the shrunken log2 fold-change in BRPF1 signal with per pathogenic allele. The y-axis represents the −log10 LRT p-adj value. Peaks that pass the significance threshold of p-adj<0.05 are colored by direction (blue, 5975; red, 1051). **(C)** Feature distribution of annotated peaks with reduced BRPF1 binding (n=5973 of 5975; LRT p-adj<0.05, log2FC<0). Peaks were annotated using ChIPseeker and grouped into the following categories: promoter (95.6%), UTR (0.3%), exon (1.2%), intron (1.4%), and intergenic (1.5%). **(D)** Average BRPF1, H3K4me3, and H3K27me3 signal at transcription start sites of BRPF1 dosage-sensitive genes (n=5220 regions) (TSS +/-3kb) by *BRPF1* genotype. **(E)** Gene-level integration of BRPF1 ChIP-seq and RNA-seq data (middle). The ChIP-seq dosage model (bottom, using the most significant peak per gene) was integrated with differentially expressed genes from the RNA-seq dosage model (left, LRT p-adj < 0.05). Genes shared between both datasets are split into four quadrants: BRPF1-down/RNA-down (n=891), BRPF1-down/RNA-up (n=449), BRPF1-up/RNA-down (n=47), BRPF1-up/RNA-up (n=30). Select genes are highlighted within the BRPF1-down/RNA-down (blue) and BRPF1-down/RNA-up (purple) quadrants. **(F)** Enrichment map depicting Gene Ontology (GO) biological process pathway terms for the genes identified in the BRPF1-down/RNA-up quadrant (n=437 of 449 tested), against a background of genes with a BRPF1 promoter peak that were also detected in RNA-seq. Select terms are labeled, with edges connecting terms with overlapping gene sets. Node size reflects gene count, and node color reflects the p-adj value. **(G)** BigWig coverage averaged per genotype at selected gene loci for BRPF1 ChIP-seq. Genes are grouped across the following categories: Wnt pathway (*CTNNB1*, *FZD2*, *SFRP2*, *DVL2*), and cell guidance (*PLXND1*, *EPHA4*, *SEMA5B*). **(H)** Heatmap of rlog-normalized, z-scored H3K4me3 and H3K27me3 signal at promoter peaks for curated genes, grouped by functional category. Genes lacking a promoter peak for the given mark are shown in grey. Samples are ordered by genotype.

### BRPF1 regulates Wnt and neural development gene promoters

To integrate BRPF1 chromatin occupancy with transcriptional response, we merged both the ChIP-seq and RNA-seq datasets. Of the genes with reduced BRPF1 binding, 1340 were also differentially expressed: 891 showed concordant downregulation, and 449 were upregulated (Figure 4E, Table S4). Enriched biological processes within the BRPF1 binding loss/RNA increase quadrant were: planar cell polarity, cell adhesion, extracellular matrix organization, and Wnt signaling (Figure 4F). In contrast, enriched biological processes within the BRPF1 binding loss/RNA loss quadrant were: cytoplasmic translation, positive regulation of cell population proliferation, and muscle system process (Figure S5B). To confirm these findings at individual loci, we visualized BRPF1 occupancy at selected gene promoters for Wnt pathway (*CTNNB1*, *FZD2*, *SFRP2*, *DVL2*) and cell guidance (*PLXND1*, *EPHA4*, *SEMA5B*) genes (Figure 4G). At each locus, BRPF1 occupancy showed a dosage-dependent reduction. Interestingly, we also identified a dosage-dependent reduction for the chromatin-associated genes *ARID1A*, *SMARCC2*, *DOT1L*, and *KMT2B* (Figure S5C).

### H3K4me3 gain accompanies *BRPF1* loss at Wnt and developmental gene loci

Loss of BRPF1 promoter occupancy was accompanied by increased expression of genes involved in Wnt signaling in hiPSCs. To understand whether BRPF1 loss alters the broader chromatin landscape at its target loci, we performed ChIP-seq for H3K4me3––associated with active promoters––and H3K27me3––associated with gene repression. The TSS profile for H3K4me3 showed a subtle shift for homozygous lines as compared to the control and heterozygous lines at BRPF1 dosage-significant loci (Figure 4D, middle). H3K27me3 signal showed a canonical bimodal enrichment profile near the TSS across all genotypes, with elevated signal in the homozygous lines (Figure 4D, right). Unlike BRPF1, changes in H3K4me3 and H3K27me3 occupancy were driven primarily by the homozygous genotype. Based on the TSS profiles, we therefore used pairwise DESeq2 Wald tests to assess changes in these marks, comparing heterozygous vs. control and homozygous vs. control separately (Figure S5D-G). H3K4me3 had 17 and 6342 differential peaks in heterozygous and homozygous lines, respectively, as compared to controls (Figure S5D). H3K27me3 had 6 and 3651 differential peaks in heterozygous and homozygous lines, respectively (Figure S5F).

However, we observed an increase in H3K4me3 in both heterozygous and homozygous lines at selected loci where BRPF1 binding was lost but expression increased (Figure 4H). At Wnt pathway genes (*CTNNB1*, *FZD2*, *SFRP2*, *DVL2*), chromatin-associated genes (*ARID1A*, *SMARCC2*, *DOT1L*, *KMT2B*), and neurodevelopmental disorder-associated genes (*FGFR1*, *AUTS2*, *FGD1*), H3K4me3 signal was higher in both genotypes compared to controls, with larger shifts in homozygous lines (significant at *FZD2*, *CTNNB1*, and *SFRP2*). In contrast, H3K27me3 signal was inconsistent across genotypes or undetectable at the same loci.

### *BRPF1* heterozygous variants impair cell migration during neural induction

Our RNA-seq and ChIP-seq data suggest that *BRPF1* variants disrupt Wnt pathway gene expression and chromatin regulation (Figures 3, 4). Therefore, we asked whether these molecular changes translate to functional defects during neural induction. We performed directed neural induction with the STEMdiff SMADi system using 3D embryoid bodies (EBs). This system models aspects of early neurulation *in vitro*: EBs undergo patterning, migration, and rosette formation, mimicking neural tube development. Briefly, hiPSCs were seeded into AggreWell 800 plates in neural induction media on Day 0 to form EBs in suspension (Figure S6A). On Day 5, EBs were transferred to matrix-coated plates. On Day 6, 24 hours after plating, EBs looked similar across genotypes (Figure 5A). On Day 8, all EBs formed neural rosettes, which are honeycomb-like structures where neural progenitor cells proliferate.

**Figure 5:**
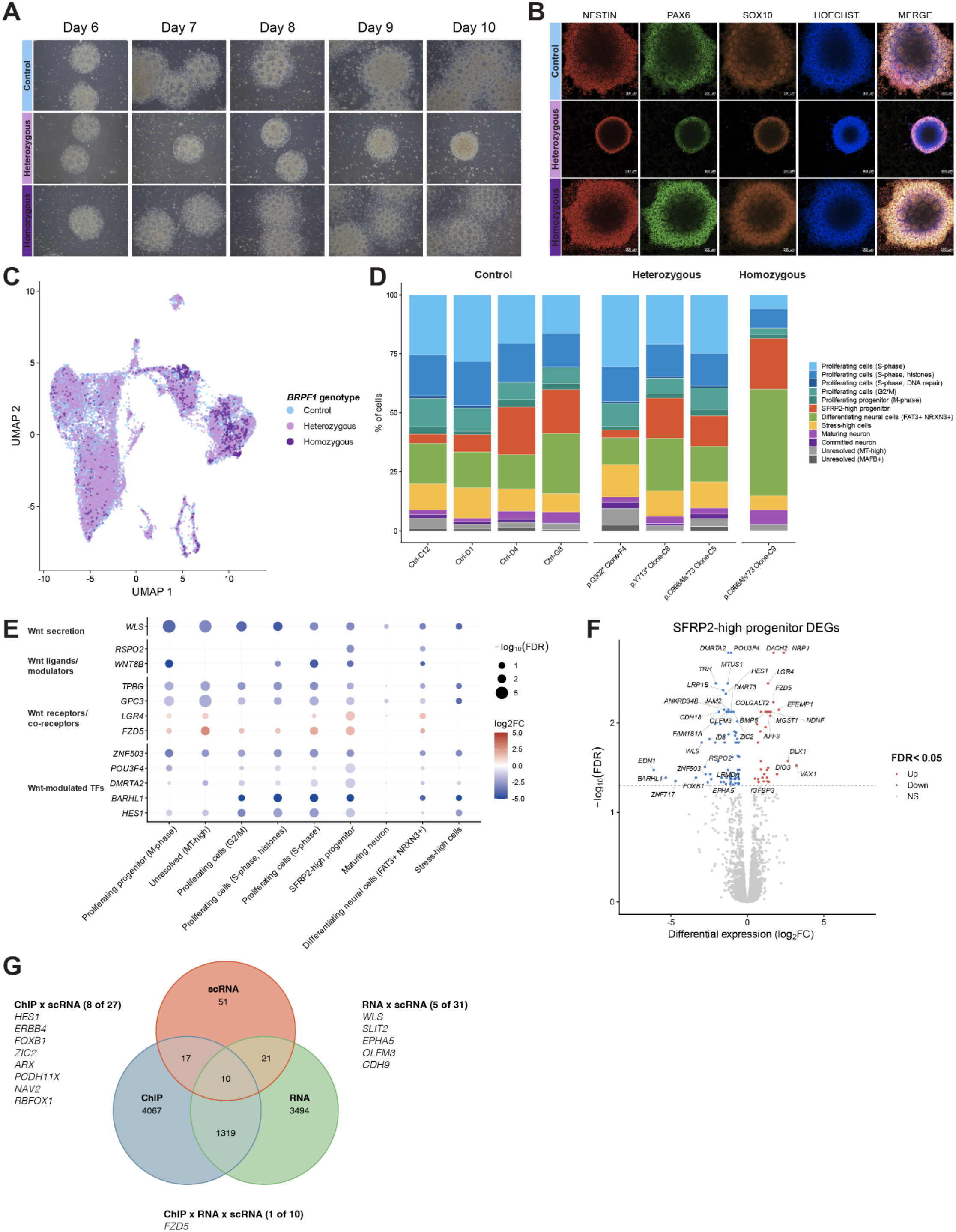
*BRPF1* heterozygous variants impair embryoid body outgrowth during neural induction. **(A)** Representative brightfield images of EBs from Days 6-10. Control: Ctrl-D1 (blue), *BRPF1* heterozygous: p.C998Afs*73 Clone-C5 (lilac), and *BRPF1* homozygous: p.C998Afs*73 Clone-C9 (purple). Day 10 brightfield images of all evaluated clones appear in Figure S6E, including the heterozygous and homozygous images shown here. **(B)** Representative immunofluorescence staining for the same cell lines in (A) at Day 10 of induction. EBs were stained for Nestin, PAX6, and SOX10. Nuclei were counterstained with Hoechst. Images are maximum intensity projections of confocal z-stacks. Immunofluorescence images of all evaluated clones, including these, are shown in Figure S6E. Scale bar, 100 µm. **(C)** UMAP projection of n=21510 single cells from Day 10 embryoid bodies across eight lines: n=4 controls (11651 cells), n=3 *BRPF1* heterozygous (9004 cells), and n=1 homozygous (855 cells). Samples are integrated with Harmony and colored by *BRPF1* genotype. **(D)** Cell type composition grouped by *BRPF1* genotype. Cells were clustered on Harmony integrated principal components (resolution 0.5) and manually annotated using germ-layer, cell cycling, and neural markers (Figure S7). Twelve populations were resolved in this analysis. Each bar shows the percentage of each annotated cell type within a single line. **(E)** Dot plot of Wnt pathway differential gene expression across nine clusters. Genes are grouped into four functional categories: Wnt secretion (*WLS*), Wnt ligands and modulators (*WNT8B, RSPO2*), Wnt receptors and co-receptors *(FZD5, LGR4, GPC3, TPBG*), and Wnt-modulated transcription factors (*HES1, BARHL1, DMRTA2, POU3F4, ZNF503*). Dot color represents log2FC, size represents - log10(FDR). **(F)** Volcano plot of pseudobulk differential expression in SFRP2-high progenitors in *BRPF1* heterozygous vs. control samples using edgeR’s quasi-likelihood F-test (n=4 control, n=3 heterozygous; 14618 genes tested). Pseudobulk counts were aggregated per sample and cell type, and only clusters with ≥30 cells per sample were retained. Significant genes at FDR < 0.05 are colored by direction: red (n=31), upregulated in heterozygous; blue (n=68), downregulated. **(G)** Venn diagram of overlapping gene targets from BRPF1 hiPSC ChIP-seq (genes with reduced promoter binding, LRT p-adj<0.05, n=5413 genes), hiPSC RNA-seq (LRT p-adj<0.05, n=4844 genes), and SFRP2-high progenitor scRNA-seq analyses (FDR<0.05; n=99 genes). Representative genes are specified for each overlap region. Circles not drawn to scale.

After Day 8, however, we observed that the EBs diverged by genotype. By Day 10, control EBs flattened and migrated out radially, transitioning from compact 3D aggregates to a 2D monolayer. In contrast, heterozygous EBs remained as tight 3D aggregates. Homozygous EBs had a looser architecture, flattening into a 2D monolayer faster than controls, beginning between Days 8 and 9 (Figure 5A). Notably, EBs derived from all three genotypes contained rosettes, indicating that *BRPF1* variants did not prevent the initiation of neural induction. However, heterozygous EBs could not complete neural induction. Because they failed to spread, the neural rosette selection reagent could not dissociate the neural progenitors within the compact aggregates (data not shown). Therefore, we stopped the protocol at Day 10 prior to neural rosette selection and used this as the endpoint for all downstream assays.

We validated that the HiBiT-BRPF1 signal was reduced in the variant lines as compared to controls (Figure S6B). However, low BRPF1 protein abundance in the EB whole cell lysates prevented quantification. Consistent with the hiPSC histone western blots, H3K23ac was reduced in the heterozygous and homozygous EBs compared to controls, though this was only significant in the homozygous EBs (p=0.0145, Figure S6C, S6D). H3K9ac, H3K14ac, and H3K18ac remained unchanged (Figure S6C, S6D).

Finally, we performed immunofluorescence on Day 10 EBs using Nestin, a neural stem cell marker, PAX6, a neural progenitor marker, SOX10, a neural crest cell marker, and Hoechst, a nuclear counterstain (Figure 5B). Whole EBs were imaged as z-stacks and merged into composite images. Control EBs showed clear rosette organization and stained positively for all markers. Heterozygous EBs were positive for all the markers at the perimeter of the EB, but showed a weak signal at the EB core, consistent with their compact, 3D aggregate structure. Z-stack imaging and merging did not resolve this. Homozygous EBs formed neural rosettes similar to controls; however, they also exhibited a peripheral outgrowth of cells that were Nestin-positive, PAX6-negative, and SOX10-negative, distinct from control and heterozygous lines. Images for EBs derived from all evaluated lines are shown in Figure S6E.

Together, these data demonstrate that the molecular features identified at the hiPSC stage manifest during *in vitro* neural development, with all three genotypes producing distinct phenotypes. The more pronounced H3K4me3 and H3K27me3 changes observed at the chromatin level in homozygous hiPSCs (GO:BP terms enriched for mitotic regulation, epithelial cell proliferation, and cell migration) may underlie the distinct homozygous EB phenotype (Figure S5E, G).

### Cell-type composition is preserved in *BRPF1* heterozygous embryoid bodies

We next asked whether *BRPF1* genotype altered cell-type proportions during induction. We performed single-cell RNA sequencing (scRNA-seq) on Day 10 embryoid bodies (EBs) undergoing neural induction: four clonal controls, three *BRPF1* heterozygous, and one *BRPF1* homozygous line (Table S1). After quality control and Harmony integration across samples, we recovered 21510 cells that passed our QC thresholds (11651 control, 9004 heterozygous, and 855 homozygous). On UMAP, cells from each genotype contributed to all major regions of the projection, indicating no region was uniquely represented by a single genotype (Figure 5C, Figure S7A).

Because cell cycle state is a biologically relevant facet of cell differentiation, we did not regress cell cycle scores in the primary analysis. Therefore, cycling cells were annotated as separate clusters (Figure S7B). Twelve sub-clusters were resolved (Figure S7C). We annotated each cluster using marker expression and cell cycle phase distribution, with module scores (canonical NPC, neurogenic, neuronal, stress, and Wnt programs) used as a supplementary annotation tool (see Methods for gene lists). For descriptive purposes, these clusters can be broadly characterized into six groups: proliferating cells (five sub-clusters), a SFRP2-high progenitor population, differentiating neural cells (FAT3+ NRXN3+), stress-high cells, early neurons (maturing and committed), and two unresolved populations.

Lineage marker expression confirmed the neuroectodermal identity of the EBs, with broad expression of neural markers (*SOX2*, *PAX6*, and *NES*) and minimal mesodermal and endodermal marker expression (Figure S7D). Among the pluripotency markers, *POU5F1* and *NANOG* expression was decreased, whereas *LIN28A* and *DPPA4* were maintained. The differentiating neural cell population was marked by *FAT3* and *NRXN3* and expressed axon-guidance, cell-adhesion, and epithelial-organization genes, including *GPC6* and *PTPRM* (Figure S7E). The SFRP2-high progenitor population was characterized by elevated expression of *SFRP2*, *PTX3*, *IGFBP3*, and *GJA1* (Figure S7E). This cluster had the highest proportion of *PAX6* expressing cells and was predominantly in G1, consistent with a neural progenitor identity (Figure S7B, Figure S7D). SFRP2, a secreted Wnt modulator, was identified above as a BRPF1 ChIP target and a DEG in hiPSC bulk RNA-seq data.

Cell-type proportions were similar across control and heterozygous lines, with proliferating sub-clusters accounting for 53% and 51% of cells, respectively (Figure 5D). The single homozygous line, however, had a reduced proportion of proliferating cells (19%) and a markedly expanded differentiating neural cell (FAT3+ NRXN3+) population (45%), which we had earlier defined as progenitors expressing axon-guidance and cell adhesion programs. This composition shift mirrored the altered EB structure observed by brightfield imaging; however, this observation is descriptive given n=1. In summary, cell-type composition was largely preserved in heterozygous EBs despite marked differences in EB morphology. Therefore, we next investigated whether *BRPF1* loss altered gene expression programs within these populations.

### *BRPF1* heterozygosity disrupts Wnt pathway gene expression during neural induction

To understand the effects of *BRPF1* heterozygosity on the transcriptome, we performed pseudobulk differential expression analysis on control (n=4) vs. heterozygous (n=3) cell lines in each cell population. Pseudobulk counts were aggregated per sample and cell type, and only clusters with ≥30 cells per sample were retained. DEGs varied across clusters, but we noted Wnt-pathway genes were broadly dysregulated across populations (Figure 5E, Table S5). We examined candidate Wnt secretion, ligand, receptor, and Wnt-modulated transcription factor genes across nine tested clusters (Figure 5E). *WLS*, a Wnt ligand secretion chaperone required for Wnt ligand trafficking, was downregulated across all nine clusters (significant in six), suggesting reduced Wnt ligand signaling across multiple populations. Wnt-modulated transcription factors *BARHL1* and *HES1* were downregulated in the SFRP2-high progenitor cluster, among others. The Wnt receptors *FZD5* and *LGR4* were upregulated in the same cluster.

### SFRP2-high progenitor dysregulation converges on the Wnt pathway

The SFRP2-high progenitor cluster showed the most extensive transcriptional response to *BRPF1* heterozygosity (99 DEGs; 68 down, 31 up, Figure 5F). DEGs included Wnt pathway members (*WLS*, *RSPO2*, *FZD5*, *LGR4*), patterning transcription factors (*FOXB1*, *ZIC2*, *DMRTA2*), and signaling genes (*EPHA5*, *EDN1*). Volcano plots for other clusters with identified DEGs are shown in Figure S7F. Gene Ontology analysis of DEGs identified that downregulated DEGs were strongly enriched for developmental programs such as brain development, animal organ morphogenesis, pattern specification process, neural precursor cell proliferation, and cell fate commitment (Figure S7G).

Next, we integrated BRPF1 ChIP-seq (genes with reduced promoter binding), bulk hiPSC RNA-seq, and SFRP2-high progenitor scRNA-seq DEGs (Figure 5G). Ten genes overlapped across all three datasets, including *FZD5*, a Wnt receptor. The overlap between ChIP-seq and scRNA-seq was 27 genes, including *HES1*, *FOXB1*, *ZIC2*, and *ARX*. The overlap between bulk RNA-seq and scRNA-seq was 31 genes, including *WLS*, the Wnt ligand secretion chaperone highlighted in Figure 5E. Taken together, Wnt dysregulation is a convergent consequence of *BRPF1* heterozygosity across developmental stages.

### *BRPF1* heterozygosity reduces WLS abundance and inferred Wnt signaling

To assess broader changes in intercellular signaling, we used CellChat to infer communication between sender and receiver cell populations based on known ligand–receptor pairs. Among the 42 detected signaling pathway families, 31 showed significantly reduced, 1 showed significantly increased predicted interaction strength in heterozygous EBs, and 3 were detected in only one genotype (Figure 6A, Table S6). Pathways with reduced or lost predicted signaling fell into three broad functional groups: Wnt signaling (WNT and ncWNT), developmental guidance cues (UNC5, SLIT, EPHA, EPHB, and NRG), and cell-adhesion and extracellular-matrix pathways (LAMININ, NCAM, and NRXN). Notably, predicted interaction strengths for canonical Wnt (WNT) and UNC5 signaling decreased to zero in heterozygous EBs. Within the canonical Wnt pathway, SFRP2-high progenitors were a major predicted source of Wnt ligands in control EBs, with WNT2B and WNT7B mediating inferred interactions with multiple neural cell populations. These interactions were not detected in heterozygous EBs (Figure S8A).

**Figure 6.**
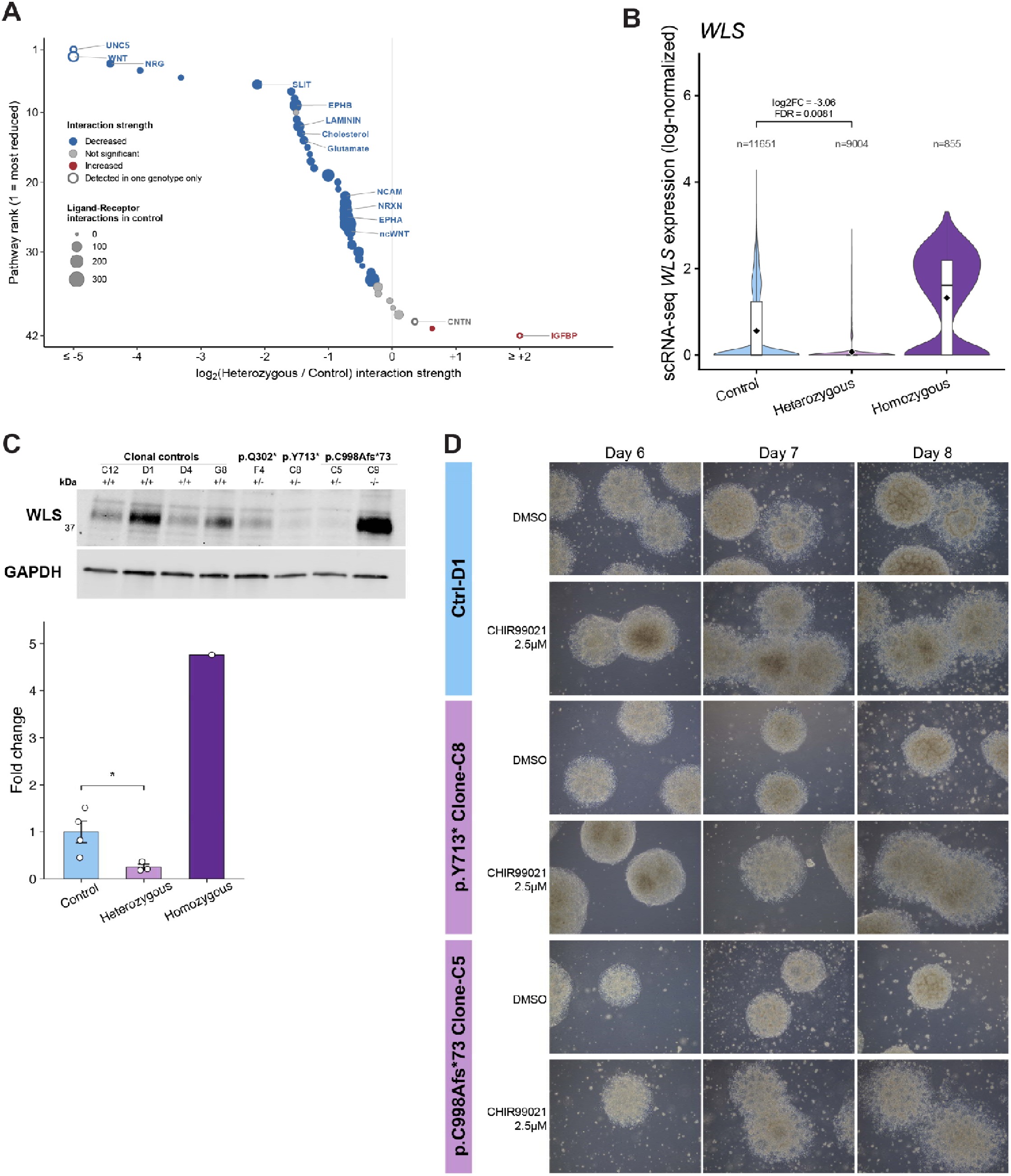
*BRPF1* heterozygosity reduces inferred canonical Wnt signaling, and downstream Wnt activation partially restores embryoid body outgrowth. **(A)** Ranked comparison of CellChat pathways in heterozygous vs. control EBs (control, n=4 lines; heterozygous, n=3 lines). Each point represents one signaling pathway. Point size is proportional to the number of ligand-receptor interactions in control EBs. The x-axis represents the log2 ratio of interaction strength in heterozygous vs. control EBs; the y-axis displays pathway rank. Pathways detected in only one genotype were placed at the axis limits (≤ −5 or ≥ +2). Point color indicates rankNet statistical significance (paired Wilcoxon signed-rank test across cluster pairs, Benjamini-Hochberg-adjusted p<0.05, applied to the 38 pathways with enough cell-group pairs to test). Blue, predicted decrease in heterozygous EBs (n=31); red, predicted increase (n=1); grey, not significant (n=6). Open symbols represent pathways with no rankNet p-value: WNT and UNC5 were detected in control EBs only, IGFBP was detected in heterozygous EBs only, and CNTN had too few cell-group pairs to test. **(B)** *WLS* RNA expression per cell in EBs grouped by genotype (control, 11651 cells across 4 lines; heterozygous, 9004 cells across 3 lines; homozygous, 855 cells across 1 line). Log2FC and FDR are derived from pseudobulk edgeR QLF for heterozygous vs. control. Homozygous comparison was not included due to sample size (n=1 line). GAPDH serves as a loading control. **(C)** WLS protein expression for control (n=4), heterozygous (n=3), and homozygous (n=1) lines with associated quantification normalized to GAPDH. Statistical comparison was performed using Welch’s t-test (control vs. heterozygous, p=0.043). Homozygous comparison was not included due to sample size (n=1 line). **(D)** Representative brightfield images of EBs from Days 6-8 of neural induction, treated with DMSO or CHIR99021 (2.5µM) from the onset of induction. Control line Ctrl-D1 (blue) and *BRPF1* heterozygous lines p.Y713* Clone-C8 and p.C998Afs*73 Clone-C5 (lilac) are shown.

Given the loss of predicted canonical Wnt signaling, we next asked whether the recurrent downregulation of *WLS* across neural cell populations extended to the protein level (Figure 5E). Pseudobulk analysis of the scRNA-seq data confirmed that *WLS* expression was reduced in heterozygous cells (log2FC = −3.06, FDR = 0.0081; Figure 6B). Consistent with this finding, WLS protein levels were also decreased in heterozygous EBs (p=0.043, Figure 6C). In contrast, WLS protein was markedly increased in the homozygous EB. Although this observation is limited to a single homozygous line (n = 1), elevated WLS expression may contribute to the distinct homozygous phenotype.

Together, the reduction in WLS and the loss of inferred canonical Wnt interactions suggest that disrupted Wnt-mediated intercellular signaling may contribute to the outgrowth defect in heterozygous EBs.

### Canonical Wnt activation partially restores outgrowth in *BRPF1* heterozygous EBs

We assessed whether activating canonical Wnt signaling downstream of ligand secretion and receptor engagement was sufficient to alter EB morphogenesis. CHIR99021 inhibits GSK3, thereby stabilizing β-catenin and activating canonical Wnt signaling intracellularly. Control and heterozygous EBs were treated with CHIR99021 (2.5 µM) or vehicle (DMSO) beginning on Day 0 and imaged through Day 8 (Figure 6D). Under vehicle treatment, heterozygous EBs remained as compact aggregates, whereas CHIR99021 treatment promoted radial outgrowth in heterozygous EBs (Figure 6D). Consistent with pathway activation, CHIR99021 induced expression of the β-catenin target genes *AXIN2* and *LEF1* across control and heterozygous lines (Figure S8B). Because CHIR99021 activates canonical Wnt signaling downstream of receptor engagement, its effects on EB outgrowth were not restricted to heterozygous lines.

Importantly, activation of canonical Wnt signaling downstream of ligand secretion and receptor engagement was sufficient to partially restore radial outgrowth in heterozygous EBs, suggesting that impaired Wnt-mediated intercellular signaling contributes to the morphogenesis phenotype.

## DISCUSSION

Here, we establish that *BRPF1* haploinsufficiency reshapes the gene regulatory landscape at Wnt pathway loci, with functional consequences for morphogenesis during human neural induction. Using the first isogenic hiPSC models carrying endogenous pathogenic *BRPF1* variants, we show that *BRPF1* loss disrupts promoter occupancy and transcriptional regulation of Wnt pathway genes. During neural induction, heterozygous EBs failed to undergo radial outgrowth despite largely preserved cell-type composition, with disruption of Wnt pathway gene expression and predicted intercellular communication. Pharmacological activation of downstream canonical Wnt signaling partially rescued the radial outgrowth defect in heterozygous EBs. Together, these findings identify Wnt pathway dysregulation as a molecular consequence of *BRPF1* haploinsufficiency and reinforce a broader paradigm in which Wnt signaling is a convergent vulnerability across chromatinopathies.

A central finding of this study is that BRPF1 directly occupies the promoters of Wnt pathway genes and modulates their expression. We identified altered regulation of genes spanning multiple levels of the Wnt pathway, including receptors (*FZD2*), signal transducers (*DVL2*), intracellular effectors (*CTNNB1*), and secreted modulators (*SFRP2*) in hiPSCs. At these loci, loss of BRPF1 chromatin occupancy was accompanied by a slight increase in H3K4me3, along with increased transcript abundance in both heterozygous and homozygous lines relative to controls. This pattern suggests that BRPF1 may constrain the expression of selected developmental genes at the pluripotent stage. Although the mechanism linking *BRPF1* loss to focal gains in H3K4me3 remains unresolved, these findings demonstrate that Wnt pathway dysregulation is already present in the pluripotent state prior to neural induction and may alter how cells subsequently respond to developmental cues.

During neural induction, *BRPF1* haploinsufficiency did not prevent cell fate specification, but impaired radial outgrowth required for neural progenitor maintenance and expansion. Control EBs generated extensive radial outgrowth, while heterozygous EBs remained as compact 3D aggregates. In contrast, homozygous EBs dispersed prematurely into a loose structure, revealing distinct morphogenetic consequences of heterozygous and homozygous *BRPF1* loss. We observed this divergence in lines carrying the same variant (p.C998Afs*73) at both zygosities. The graded reduction in BRPF1 occupancy in hiPSCs did not translate into a progressive impairment of radial outgrowth. Modeling *BRPF1* deficiency exclusively in the homozygous lines would have obscured the phenotype associated with heterozygosity in IDDDFP.

Wnt pathway disruption emerged as a recurrent transcriptional signature across cell types in heterozygous EBs. scRNA-seq showed that components involved in ligand production, receptor engagement, secretion, and Wnt-responsive transcription were altered across neural progenitor populations. Of particular interest was *WLS*, which encodes a carrier required for the trafficking and secretion of palmitoylated Wnt ligands^41^. Biallelic pathogenic variants in *WLS* result in Zaki syndrome, a multisystem developmental disorder characterized by microcephaly, craniofacial, cardiac, renal, and skeletal abnormalities^42^. In this disorder, Wnt ligand trafficking and secretion is reduced, resulting in impaired neurodevelopment through disrupted neural progenitor cell-cycle progression^42^. Both *Wls* homozygous knock-in and *Brpf1* knockout mouse models disrupt cortical lamination and dentate gyrus hypoplasia^39,42^. EBs derived from Zaki syndrome patient hiPSCs were significantly smaller than control, and activation of downstream Wnt signaling with CHIR99021 partially restored their size^42^. The reduction of WLS across heterozygous EB populations––at the transcript and protein levels—therefore provides a plausible mechanism through which *BRPF1* haploinsufficiency could impair intercellular Wnt signaling during neural morphogenesis. By contrast, WLS protein was increased in the homozygous EB. Although this observation is limited to a single homozygous line, differential WLS abundance may contribute to the divergent morphology of heterozygous and homozygous EBs.

Consistent with this pathway-level transcriptional disruption, CellChat predicted a broad reduction in intercellular signaling in heterozygous EBs, including complete loss of inferred canonical Wnt communication. In control EBs, the SFRP2-high progenitor population was predicted to serve as the principal source of canonical Wnt ligands, with WNT2B and WNT7B engaging FZD2, FZD3 or FZD7 together with the LRP6 co-receptor on surrounding populations. None of these predicted interactions were identified in heterozygous EBs. The SFRP2-high progenitor population was retained in heterozygous EBs, indicating that the absence of inferred canonical Wnt signaling did not result from loss of this ligand-producing population. Although these analyses are inferential, they support a model in which *BRPF1* haploinsufficiency disrupts both cell-intrinsic Wnt pathway gene expression and the coordinated intercellular signaling programs that accompany EB morphogenesis.

Our findings place BRPF1 within a broader pattern of Wnt pathway dysregulation across chromatinopathies. This connection is particularly relevant to KAT6A, the catalytic subunit of the KAT6-BRPF1 complex. In mouse models of *KAT6A* deficiency, reduced RSPO2/Wnt signaling in hippocampal CA3 neurons results in learning deficits that are reversed by restoring RSPO2^9^. In human neural differentiation models of KDM5C-associated intellectual disability, CUT&RUN identified KDM5C occupancy at Wnt pathway genes, including *CTNNB1*, supporting direct chromatin regulation of Wnt pathway output during neurodevelopment^43^. Complementary studies of KDM2B in dorsal telencephalon development show that inappropriate activation of canonical Wnt signaling impairs hippocampal morphogenesis, progenitor differentiation, and migration^34^. Together with our data, these studies suggest that Wnt signaling is a developmentally sensitive pathway whose timing, strength, and directionality are shaped by chromatin regulators.

These findings support further investigation of Wnt signaling as a therapeutic target in IDDDFP. CHIR99021, which activates canonical Wnt signaling downstream of ligand secretion and receptor engagement, promoted radial outgrowth in *BRPF1* heterozygous EBs and induced expression of the β-catenin target genes *AXIN2* and *LEF1*. Thus, despite reduced WLS abundance, heterozygous EBs retained capacity to respond to intracellular activation of canonical Wnt signaling. Although CHIR99021 also promoted outgrowth in control EBs, the response of heterozygous EBs demonstrates that the outgrowth phenotype is pharmacologically modifiable. Whether later activation can restore outgrowth once the phenotype is established remains unknown. Restoring *WLS* expression in heterozygous progenitors and assessing both ligand secretion and radial outgrowth would directly test the contribution of WLS to this phenotype.

By establishing the first isogenic hiPSC model carrying endogenous pathogenic *BRPF1* variants, our study links *BRPF1* loss to dysregulation of Wnt pathway genes and impaired neural morphogenesis, identifying altered Wnt signaling as a mechanism underlying IDDDFP.

## METHODS

### Novel *BRPF1* variants

Clinical information was obtained under UCLA IRB protocols 18-001553 and 11-001087 with informed consent from either the participant or legal guardian. Two novel pathogenic variants in *BRPF1* were identified through clinical genetic testing in patients presenting with features consistent with IDDDFP (OMIM #617333). p.Y713* was identified by whole genome sequencing (CentoGenome Solo, Centogene) and p.C998Afs*73 was identified by a targeted gene panel (ASD/ID Xpanded Panel, GeneDx). No patient-derived biological samples were used in this study.

### hiPSC culture

The PGP1 hiPSC lines were purchased from Synthego: WT cell pool as well as the HiBiT-BRPF1 clones A3 and B3. Cell lines were karyotypically normal and mycoplasma tested. Cells were maintained in mTESR Plus medium (Stem Cell Technologies, 50-203-6627) on ESC-qualified Geltrex basement membrane matrix (1:100, Gibco, A1413202). Cells were passaged with Accutase (Gibco, A1110501) and seeded in basal media with 10 µM ROCK inhibitor Y-27632 dihydrochloride (Tocris Bioscience, 1254) at approximately 31,250 cells/cm2.

### Genome editing

The PGP-1 HiBiT-BRPF1 clone A3 was used for genome editing. ssODN and crRNA sequences were designed using the IDT-AltR tool for the following variants: p.Q302*, p.R568Efs*3, p.Y713*, p.C998Afs*73, and p.R1100*. ssODN and crRNA sequences are provided in a table below. RNPs were assembled using the custom crRNA, tracrRNA (IDT, 10007810), and HiFi Cas9 (IDT, 1081060) according to IDT’s Homology Directed Repair in iPSCs protocol. Briefly, hiPSCs were pre-treated in ROCK inhibitor for at least 1 hour prior to nucleofection. 200,000 cells per intended edit were combined with HiFi Cas9 along with both the edit-specific ssODN and RNP, and electroporation enhancer (IDT, 1075915) according to protocol. Cells were nucleofected using the Lonza 4D-Nucleofector X Unit using the Primary Cell P3 kit with program CA-137. Following nucleofection, cells were recovered in mTESR plus media with HDR enhancer (IDT, 10007910), 0.5uM AZD7648 (Selleck, S8843), 10 µM ROCK inhibitor, and 1X CloneR2 (Stem Cell Technologies, 100-0691). Cells were recovered for three days before expanding and seeding for single cell cloning.

### Single cell cloning

Cells were seeded using limiting dilution into 96-well plates pre-coated with Geltrex matrix in mTESR plus with 10 µM ROCK inhibitor and 1X CloneR2. Following seeding, cells were undisturbed for 48 hours. A full media change was performed with CloneR2 in mTESR plus. All subsequent media changes were performed every other day without supplements. Wells were scored at Days 5 and 6, and only wells with single colonies were selected. Clones were split into two 96-well plates around Days 10-12. One plate was used for expansion, and the other was used for gDNA extraction and Sanger sequencing.

### gDNA extraction, PCR, and Sanger sequencing

96-well: Media was removed from the 96-well plate. 20uL of the QuickExtract DNA Extraction Solution (Fisher, NC0302740) was added to each well. The wells were scraped and the solution was moved into a 96-well PCR plate and incubated with the following program: 65°C for 15min, 68°C for 15 min, and 98°C for 10 min. 2uL of the extracted solution was used for PCR. Cell pellets: DNA was extracted from cultured cell pellets using the Zymo Quick-DNA Miniprep kit (Zymo, D3024) according to protocol.

PCR was performed using the Thermo Scientific Phire Green Hot Start II PCR Master Mix (Fisher, F124S) according to manufacturer’s instructions. Primer sequences are provided in a table below. PCR products were purified using the QIAquick PCR Purification Kit (Qiagen, 28106) and submitted for Sanger sequencing through Genewiz.

### Immunofluorescence and confocal microscopy

Cells were grown on either Geltrex-coated coverslips (Carolina Biological Supply, 633029) or glass bottom plates (Fisher, NC0397150). Cells were fixed using 4% paraformaldehyde in PBS (Fisher, AAJ19943K2) for 10 minutes at RT. Fixative was removed and cells were washed with DPBS. Cells were permeabilized in 0.2% Triton X-100 in PBS for 10 minutes at RT. Permeabilization solution was removed and slips/wells were washed in DPBS. Next, slips/wells were blocked with 5% normal donkey serum (Jackson Labs, 017-000-121) supplemented with 0.05% Tween-20 in PBS for 1 hour at RT. Primary antibody was added in blocking solution at a dilution according to manufacturer’s instructions overnight at 4°C. The following day, primary antibody was removed and the slips/wells were washed with DPBS. Secondary antibody was added in blocking solution at 1:500 dilution for 1 hour at RT, protected from light. Following incubation, secondary was removed and slips/wells were washed with DPBS. Slips were mounted onto glass slides using ProLong Glass Antifade Mountant with NucBlue Stain (Fisher, P36985) and left to cure overnight in the dark. For the glass bottom plates, following secondary stain, wells were counterstained with Hoechst solution (Thermo, H3570) for 10 minutes at RT. Following incubation, wells were washed in PBS and plates were sealed with parafilm and stored in 4°C until imaging. All antibodies used can be found in a table below. All slides and plates were imaged on a Zeiss LSM 880 Confocal Laser Scanning Microscope.

### Protein extraction

Whole cell lysate: Washed cell pellets were vortexed with Cell Lysis Buffer (Cell Signaling Technology, 9803) and incubated for 20-30 minutes at 4°C. Following incubation, lysates were spun at maximum speed for 15 minutes at 4°C. Clarified lysate was quantified using a BCA assay and stored in −80C until further use.

Acid-extraction of histones from hiPSCs: washed cell pellets were resuspended in nuclear lysis buffer (10 mM HEPES, 1.5 mM MgCl2, 10 mM KCl, 0.34 M sucrose, 10% glycerol, 1 mM DTT, 1X protease inhibitor) supplemented with 0.1% Triton X-100, incubated on ice for 8 minutes, and pelleted at 4500g for 5 minutes at 4°C. Nuclei were washed once in lysis buffer and pelleted again at 4500 × g for 2 minutes at 4°C. Histones were extracted from the nuclear pellet in 50 µL extraction solution (10% glycerol, 0.4 M H2SO4, 0.2% 2-mercaptoethanol) for 10 minutes on ice. The soluble fraction was recovered by centrifugation at maximum speed for 10 minutes at 4°C. Histones were precipitated by addition of trichloroacetic acid to a final concentration of 25% and pelleted at maximum speed for 10 minutes at 4°C. Samples were washed with 1 mL ice-cold ethanol followed by a 10 minute incubation at −80°C. Samples were centrifuged again at maximum speed for 10 minutes at 4°C. Supernatant was removed and pellets were air-dried for 5-10 minutes. Histones were resuspended in 100µL water and boiled for 10 minutes. Histone concentrations were determined by BCA assay, and lysates were stored at −80°C until use.

Histone extraction from embryoid bodies: histones were extracted using the Epigentek Inc EpiQuik Total Histone Extraction Kit (Fisher, NC9892093) according to manufacturer’s instructions.

### Western blotting and protein quantification

Quantified samples were prepared with 4X Laemmli Sample Buffer (Biorad, 161-0747) supplemented with 2-mercaptoethanol and boiled at 95°C for 5 minutes. Samples were loaded on 4-20% Biorad pre-cast SDS-PAGE gel. Proteins were subsequently transferred onto a nitrocellulose membrane using a semi-wet transfer system on the high molecular weight setting (Biorad, 1704271). The membrane was blocked for 1 hour at RT using 5% milk in TBST. Primary antibody was added in blocking solution at manufacturer’s recommendations overnight 4°C. A full list of antibodies used is below. Following incubation, the membrane was washed three times in TBST and incubated with recommended dilution of conjugated secondary antibody in blocking buffer at room temperature for 1 hour at RT. The membrane was then washed three times with TBST. Blots were either imaged on the Biorad ChemiDoc Imaging System or the LI-COR Odyssey.

Western blot band intensities were quantified in ImageJ. For each lane, the target signal was normalized to the corresponding loading control. The fold change of each sample was calculated relative to the mean of the control samples. Group differences across *BRPF1* genotypes were assessed in R (v.4.2.1) by a one-way ANOVA followed by Tukey’s HSD post-hoc test. Control versus heterozygous comparisons were performed in R by Welch’s t-test. Data are visualized as mean ± SEM with individual biological replicates overlaid.

### Cell growth

Cell growth was measured using the CellTiter-Glo® Luminescent Cell Viability Assay (Promega, G7572) per manufacturer’s instructions. Briefly, hiPSCs were seeded at 5000 cells/well in triplicates in 96-well plates containing mTeSR Plus with ROCK inhibitor. ROCK inhibitor was withdrawn on day 2. Plates were read on days 1, 2, and 3. Medium-only luminescence was subtracted from luminescence values, and values were expressed relative to day 1 for each line.

### Neural induction

Approximately 2-2.5x10^6^ hiPSCs were resuspended in STEMdiff™ SMADi Neural Induction Medium (Stem Cell Technologies, 08581) supplemented with ROCK inhibitor. Cells were seeded in AggreWell 800 plates pre-rinsed with anti-adherence rinsing solution. Embryoid bodies (EBs) formed within 24 hours of seeding, with 50% of the cells incorporated into the EB. Three-quarters of the medium was exchanged daily. On day 5, six-well dishes or glass-bottom plates were pre-coated with ESC-qualified Geltrex matrix, and EBs were harvested using a dual cell strainer and replated onto the coated surfaces. On day 8, EBs were assessed visually for neural rosette formation. Complete medium changes were performed daily until day 10, when cells were harvested for downstream assays. For Wnt pathway activation, EBs were generated as above and treated with either 2.5µM CHIR99021 (CST, 54290) or an equal volume of DMSO from Day 0, with compound refreshed at each daily media change. EBs were imaged using a Zeiss AX10 microscope.

### RNA extraction, library preparation, and sequencing

RNA was extracted using the PureLink RNA Mini Kit (Fisher, 12-183-025) with on-column DNase treatment according to manufacturer’s instructions. RNA quality was assessed using RNA TapeStation (Agilent, 5067-5576) and quantity was assessed using the RNA broad range Qubit (ThermoFisher, Q10210). 700ng of RNA was used as input for library preparation with the NEBNext Ultra II Directional RNA Library Prep Kit for Illumina (New England Biolabs, E7760L) according to the manufacturer’s instructions, with rRNA depletion performed using the QIAseq FastSelect –rRNA HMR Kit (Qiagen, 334387). Library quality was assessed using D1000 TapeStation (Agilent, 5067-5582) and quantity was assessed using the DNA broad range Qubit (ThermoFisher, Q32850). Libraries were pooled equimolarly according to the Illumina pooling calculator and sequenced on a NextSeq 2000 300-cycle kit to achieve approximately 30 million paired-end reads per sample.

### qPCR

RNA was extracted using the RNeasy Mini Kit using RNase-Free DNase (Qiagen; 74104, 79254). RNA quality and quantity was assessed as described above. 1ug of RNA was used as input for cDNA synthesis using the SuperScript™ IV First-Strand Synthesis System (ThermoFisher, 18091050) according to manufacturer’s instructions. qPCR was performed using PowerTrack SYBR Green Master Mix (Thermo, A46109) on QuantStudio (ThermoFisher). Expression of *AXIN2* and *LEF1* was normalized to *ACTB* then the relative mean of the control samples using the 2^−ΔΔCq method. Primer sequences, provided by the Dawson lab, are listed in the table below.

### ChIP-seq

ChIP-seq was performed on hiPSCs grown to 80–90% confluency for BRPF1, H3K4me3, and H3K27me3. BRPF1 samples underwent dual fixation with DSG and formaldehyde, whereas histone ChIP samples were single fixed with methanol-free formaldehyde only. Briefly, cells were fixed with 2 mM DSG (ThermoFisher, 20593) for 30 minutes at room temperature, washed with PBS, and then crosslinked with 1% methanol-free formaldehyde (ThermoFisher, 28908) for 10 minutes at room temperature. Formaldehyde crosslinking was quenched with glycine at a final concentration of 0.125M for 5 minutes at room temperature. Cells were washed twice using ice-cold PBS supplemented with protease inhibitors (SigmaAldrich, 11697498001), then harvested by scraping and stored in −80C until the lysis step.

Next, pellets were resuspended in cell lysis buffer (1% SDS, 50mM Tris-HCl, 20mM EDTA) and supplemented with protease and phosphatase inhibitors. Lysates were sonicated using the Diagenode Bioruptor on high for 10 cycles (30s on, 30s off) in Biorupter TPX tubes (Fisher, NC1463349). 10ul of sonicated lysate underwent reverse crosslinking to verify 200-600bp chromatin fragments on a 2% agarose gel. The remaining lysate was placed in −80C until IP. Sonicated chromatin was diluted in 1:10 in IP dilution buffer (0.01% SDS, 16.7mM Tris-HCl, 1.2mM EDTA, 1.1% Triton X-100, 167mM NaCl) supplemented with protease and phosphatase inhibitors. Samples were pre-cleared with 30ul of Protein G Dynabeads (Invitrogen, 10004D) with end-over-end rotation for 2 hours at 4°C. 5% sample was saved as an input control. Pre-cleared chromatin was incubated with either 10ul of BRPF1, 20ul of H3K4me3, or 20ul of H3K27me3 antibody with end-over-end rotation overnight at 4C. The following day, antibody-chromatin complexes were incubated with 30ul of Protein G Dynabeads with rotation for 2 hours at 4°C. Samples were washed with rotation at room temperature for 4 minutes, twice each with low-salt buffer (50mM HEPES, 0.1% SDS, 1% Triton-X-100, 0.1% Sodium Deoxycholate, 1mM EDTA, 140mM NaCl), high-salt buffer (50mM HEPES, 0.1% SDS, 1% Triton-X-100, 0.1% Sodium Deoxycholate, 1mM EDTA, 500mM NaCl), LiCl buffer (20mM Tris-HCl (pH 8.0), 0.5% NP-40, 0.5% Sodium Deoxycholate, 1mM EDTA, 250mM LiCl), and TE buffer (10mM Tris-HCl (pH 8.0), 1mM EDTA). Samples were sequentially eluted using elution buffer (1% SDS, 50mM Tris-HCl (pH 8.0), 1mM EDTA) and TE buffer (with 0.67% SDS), and the eluates were pooled.

Eluted samples underwent reverse crosslinking at 65°C overnight. The next day, 50ug of RNase A (ThermoFisher, FEREN0531) was added at 37°C for 1 hour, followed by 20ug of Proteinase K (Invitrogen, 25530049) at 55°C for 2 hours. DNA purification was performed using Zymo ChIP DNA Clean & Concentrator kit (Zymo, D5205). DNA libraries were generated from the Active Motif DNA Library Prep kit (Active Motif, 53220) according to manufacturer’s instructions. Libraries were pooled equimolarly according to the Illumina pooling calculator and sequenced on a NovaSeqX 10B 300-cycle kit to achieve approximately 50 million paired-end reads per sample.

### scRNA-seq

Day 10 EBs were harvested using PluriSTEM™ Dispase-II Solution (Fisher, SCM133) for 10 minutes at 37°C. EBs were collected, supplemented with DMEM-F12, and spun at 250xg for 5 minutes at RT. Supernatant was removed and the cell pellet was resuspended in Accumax (Fisher, 50-927-1) for 10 minutes at 37°C. EBs were mixed gently with a wide-bore P1000 tip to break up the cell aggregates. Cells were quenched in DMEM-F12 and spun at 250xg for 5 minutes at RT. Supernatant was removed, cells were resuspended in DMEM-F12 and passed through a 37µM cell strainer. Cells were counted, pelleted at 300xg for 5 minutes at 4°C, washed in PBS containing 1% BSA, and resuspended in PBS with 1% BSA. 5,000 cells per sample were loaded onto the Chromium X for single cell capture and library preparation using the GEM-X Universal 3’ Gene Expression v4 4-plex Reagent Kit with On-Chip Multiplexing (10x Genomics, PN-1000779) and the GEM-X OCM 3’ Chip Kit v4 4-plex (10x Genomics, PN-1000952), according to the manufacturer’s instructions. Library quality was assessed using D1000 TapeStation (Agilent, 5067-5582) and quantity was assessed using the DNA broad range Qubit (ThermoFisher, Q32850). Libraries were pooled equimolarly according to the Illumina pooling calculator. Libraries were sequenced on a NovaSeq X using a 1.5B reagent kit (paired-end, 28 × 90) to a target depth of 20,000 paired-end reads per cell.

### RNA-seq analysis

Raw fastq reads were processed using an established RNA-seq pipeline^33^. Reads were aligned to the human genome (GRCh38, GENCODE release 31) using STAR (v2.7.10a) and gene count tables were generated using featureCounts (v1.6.5)^44,45^. Allele specific expression was measured by counting the number of reference or variant reads at each variant position in IGV. Regularized log (rlog) transformed values were used for PCA on the top 500 most variable genes. We created a DESeq2 (v.1.38.3) model using a linear dosage variable coded as the number of pathogenic *BRPF1* alleles present (control=0, heterozygous=1, homozygous=2) and used a likelihood ratio test (LRT) to identify genes with dosage-dependent gene expression changes^46^. The log2 fold change (log2FC) represents the change in gene expression associated with each additional *BRPF1* pathogenic allele. Negative log2FC values indicate decreased gene expression with increasing *BRPF1* pathogenic allele dosage. Positive log2FC values indicate increased gene expression with increasing *BRPF1* pathogenic allele dosage. Differentially expressed genes were defined by an adjusted p-value<0.05 (Benjamini-Hochberg corrected). For per-gene trajectories, normalized read counts for each DEG were z-scored and averaged within each genotype. To characterize genotype specific effects, a separate DESeq2 model with a three-level factor design was used to derive a pairwise Wald contrast for heterozygous vs. control and homozygous vs. control comparisons. Shrunken log2fold changes were estimated using ashr (v.2.2.63)^47^. For gene set enrichment analysis (GSEA), genes were ranked by sign(log2FC) x -log10(p-value). GSEA was performed using the gene ontology biological process gene set using gseGO from clusterProfiler (v4.6.2)^48^. Terms were collapsed using the simplify function at a semantic similarity cutoff of 0.7. For over-representation analysis, DEGs were split by direction of effect against a background of all tested genes.

### ChIP-seq analysis

ChIP-seq reads were processed using nf-core/chipseq(v2.1.0)^49^. Peaks were called using MACS3 with narrow peak settings for BRPF1 and H3K4me3, and broad peak settings for H3K27me3^50^. Read counts at consensus peaks were quantified using featureCounts, and peaks with fewer than 10 reads across all samples were filtered out. Peaks were annotated to the nearest gene using ChIPseeker (v.1.34.1), with a TSS window of +/-3000bp^51^. TSS profiles at BRPF1 dosage-sensitive gene promoters were computed with deepTools (v.3.5.5) computeMatrix. To identify dosage-driven changes in BRPF1 chromatin occupancy, we created a similar DESeq2 (v.1.38.3) model using a linear dosage variable coded as the number of pathogenic BRPF1 alleles present (control=0, heterozygous=1, homozygous=2) and used a likelihood ratio test (LRT)^46^. Shrunken log2 fold changes (log2FC) were estimated with ashr. Significant peaks were defined by an adjusted p-value<0.05 (Benjamini-Hochberg corrected). Because TSS profiles showed H3K4me3 and H3K27me3 changes were primarily driven by the homozygous genotype, these marks were analyzed using pairwise Wald contrasts for heterozygous vs. control and homozygous vs. control as described in the RNA-seq analysis. BRPF1 significant dosage-sensitive ChIP targets were annotated by H3K4me3 and H3K27me3 status at p-adj<0.05. To integrate ChIP-seq and RNA-seq datasets, BRPF1 ChIP-seq dosage LRT results were joined with the RNA-seq dosage LRT results by gene symbol. Shared significant genes were stratified log2FC direction across four quadrants: BRPF1 binding lost/RNA decrease, BRPF1 binding lost/RNA increase, BRPF1 binding gained/RNA decrease, BRPF1 binding gained/RNA increase. For over-representation analysis BRPF1 dosage-sensitive genes were tested against a background of all genes with a BRPF1 promoter peak detected in the LRT. Terms were collapsed using the simplify function at a semantic similarity cutoff of 0.7.

### scRNA-seq analysis

Sequencing reads were demultiplexed and aligned to the human reference genome (GRCh38) using Cell Ranger (v9.0.1). Ambient RNA contamination was removed with CellBender (v.0.2.1), and doublets were removed using DoubletFinder (v2.0.6) with an expected doublet rate of 7.5%^52,53^. Cells were filtered to remove low-quality barcodes (fewer than 300 or more than 8000 genes per cell, fewer than 750 or more than 50000 UMI counts, or mitochondrial fraction > 5%). We retained 21510 cells across all eight samples. Data were normalized using SCTransform and batch effects across samples were corrected using Harmony (v.1.2.3), performed in Seurat (v5.3.0) in R (v.4.5.0)^54,55^. Dimensionality reduction was performed by PCA, and UMAP clustering was computed on the top 30 Harmony-corrected principal components^56^. Clustering was performed using the Leiden algorithm at 0.5 resolution^57^. We resolved 12 clusters.

Clusters were manually annotated using germ layer, cell cycle, and neural subtype marker genes. We also generated module scores using AddModuleScore with five gene sets: NPC (*SOX2, NES, VIM, PAX6, HES1, HES5, FABP7*), neurogenic (*EOMES, DLL1, DLL3, NEUROG1/2, ASCL1*), neuron (*DCX, STMN2, TUBB3, ELAVL4, MAP2, NEFM*), stress (*HSPB1, FOS, JUN, ATF3, FTL, FTH1*), and SFRP2/Wnt (*SFRP2, PTX3, IGFBP3, FZD2, CTNNB1, DVL2, SFRP1*) to facilitate cluster identification.

Pseudobulk differential expression between heterozygous and control cells was performed using edgeR (v4.8.2) quasi-likelihood F-test, with significance defined as FDR<0.05^58^. For GO over-representation analysis, DEGs split by direction were tested using enrichGO from clusterProfiler (v4.18.4) against a background of genes detected in greater than 10% of that cluster’s cells^48^. Cell-cell communication was inferred using CellChat (v2.2.0) with the CellChatDB.human ligand-receptor database (triMean method, min.cells=10)^59^. Analysis was performed on control and heterozygous cells.

## Methods Tables

ssODN and crRNA sequences

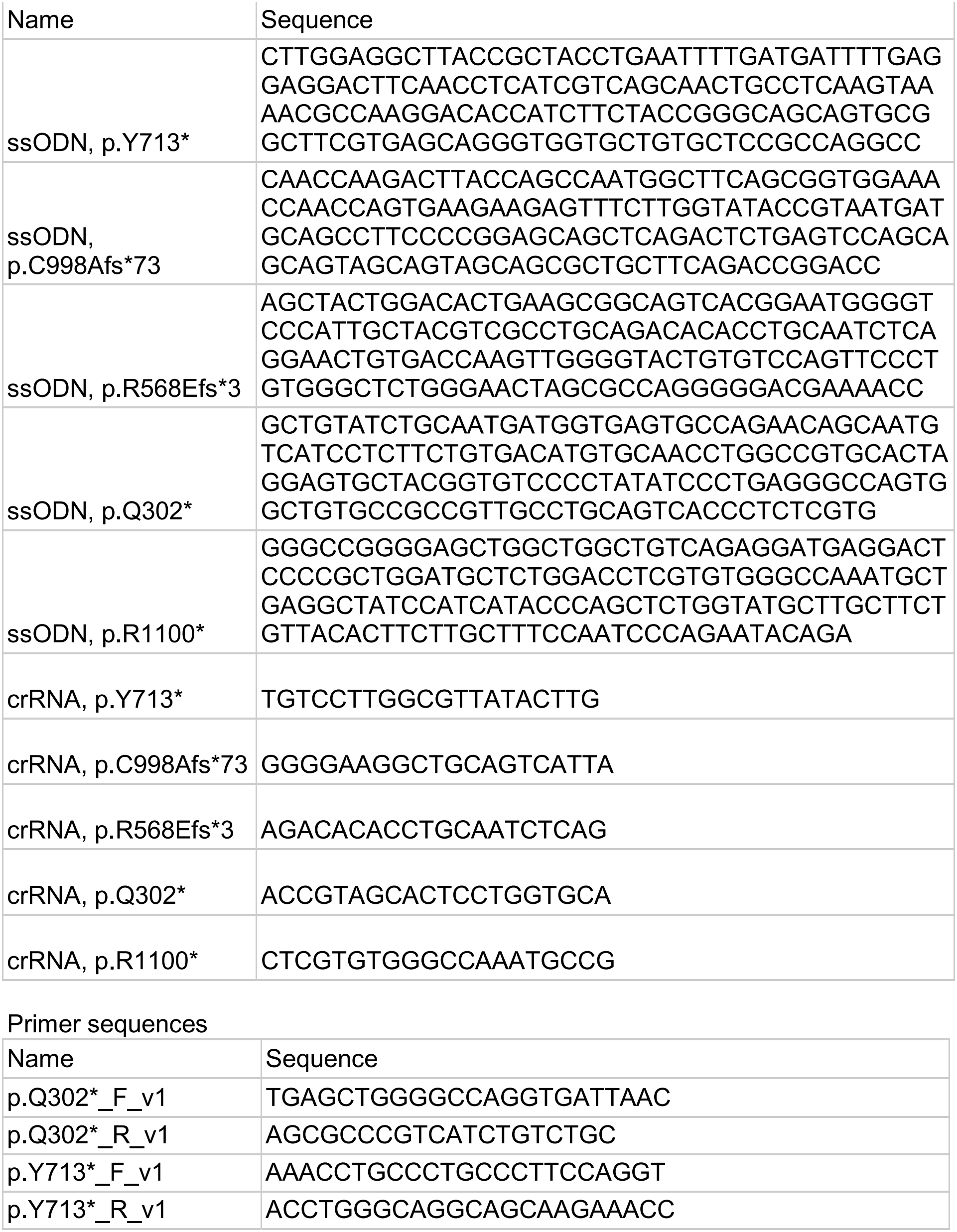
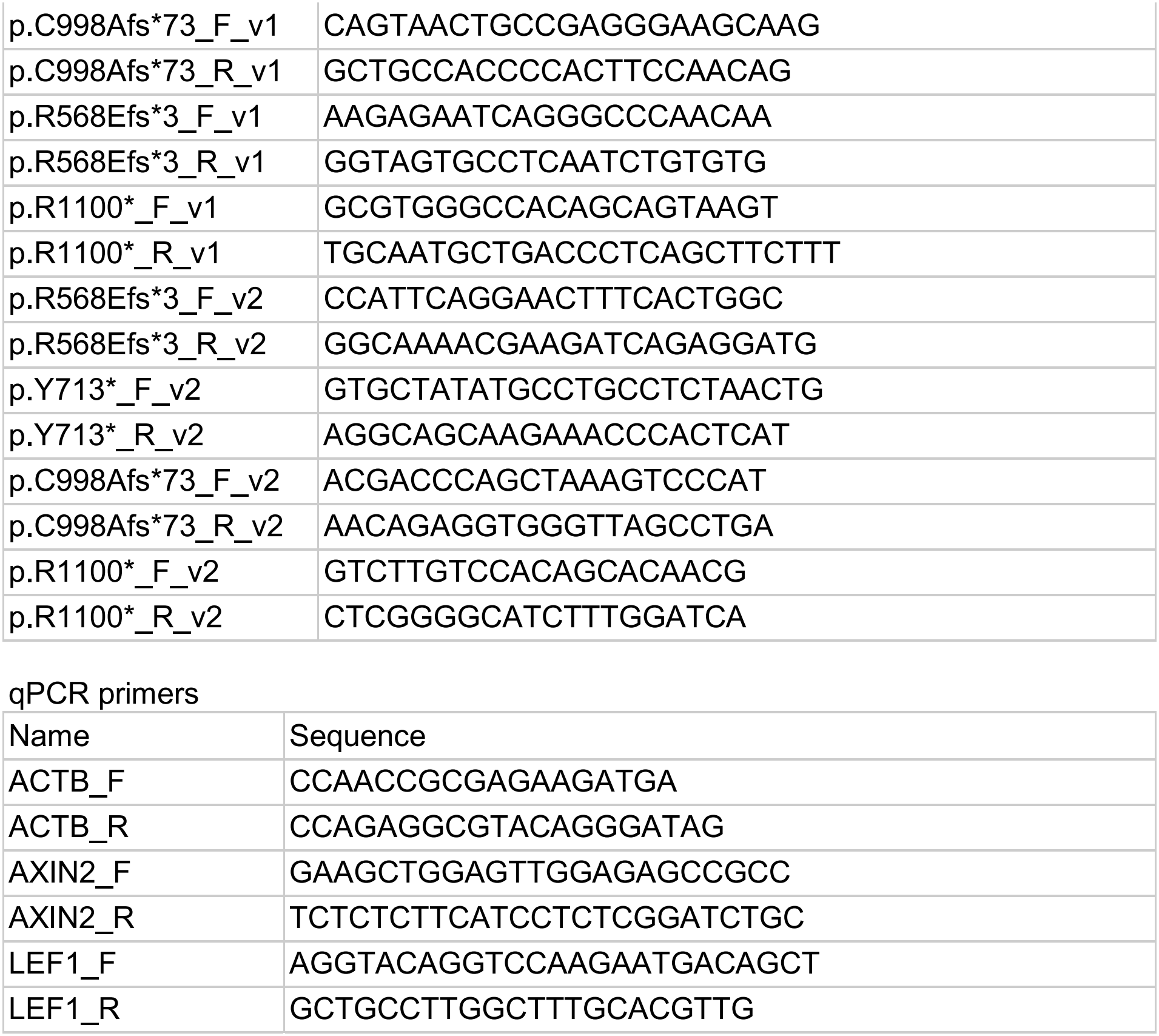

Antibodies

|  |  |
|---|---|
| Nanog (D73G4) XP® Rabbit mAb | Cell Signaling Technologies, 4903S |
| Oct-4 (D7O5Z) Mouse mAb | Cell Signaling Technologies, 75463S |
| Pax6 (D3A9V) XP® Rabbit mAb #60433 | Cell Signaling Technologies, 60433 |
| Nestin Mouse anti-Human, Clone: 10C2 | MilliporeSigma, MAB5326MI |
| Human SOX10 Antibody | R&D Systems, AF2864 |
| IgG (H+L) Highly Cross-Adsorbed Donkey anti-Rabbit, Alexa Fluor™ 488, Invitrogen™ | Fisher, A21206 |
| Invitrogen™ Donkey anti-Goat IgG (H+L) Cross-Adsorbed Secondary Antibody, Alexa Fluor™ 647 | Fisher, A21447 |
| Donkey anti-Mouse IgG (H+L) Highly Cross-Adsorbed Secondary Antibody, Alexa Fluor Plus 555 | Fisher, PIA32773 |
| Anti-HiBiT Monoclonal Antibody | Promega, N7200 |
| Lamin B1 (D4Q4Z) Rabbit mAb | Cell Signaling Technologies, 12586S |
| Acetyl-Histone H3 (Lys23) (D6Y7M) Rabbit mAb | Cell Signaling Technologies, 14932S |
| Acetyl-Histone H3 (Lys18) Antibody | Cell SIgnaling Technologies, 9675S |
| Acetyl-Histone H3 (Lys14) (D4B9) Rabbit mAb | Cell Signaling Technologies, 7627S |
| Acetyl-Histone H3 (Lys9) (C5B11) Rabbit mAb | Cell Signaling Technologies, 9649S |
| Histone H3 (96C10) Mouse Monoclonal Antibody | Cell Signaling Technologies, 3638S |
| BRPF1 (F4F2X) Rabbit mAb | Cell Signaling Technologies, 61544T |
| Tri-Methyl-Histone H3 (Lys27) (C36B11) Rabbit Monoclonal Antibody | Cell Signaling Technologies, 9733L |
| Tri-Methyl-Histone H3 (Lys4) (C42D8) Rabbit Monoclonal Antibody | Cell Signaling Technologies, 9751L |
| Goat anti-mouse IgG-HRP | Santa Cruz, sc-2969 |
| LI-COR IRDye 800CW Goat anti-Mouse IgG Secondary Antibody (0.5 mg) | Fisher, NC9401841 |
| LICOR IRDye 800CW Goat anti-Rabbit IgG Secondary Antibody (0.5 mg) | Fisher, NC9401842 |
| LI-COR IRDye 680RD Goat anti-Rabbit IgG Secondary Antibody (0.5 mg) | Fisher, NC0252291 |
| SuperSignal™ West Atto Ultimate Sensitivity Substrate | Fisher, PIA38556 |
| Nano-Glo® HiBiT Blotting System | Promega, N2410 |
| hFAB™ Rhodamine Anti-Actin Primary Antibody | Biorad, 12004163 |
| MilliporeSigma™ GPR177 Mouse anti-Human, Clone: YJ5 | Fisher, MABS87MI |
| GAPDH (14C10) Rabbit Monoclonal Antibody | Cell Signaling Technologies, 2118 |

## DATA AVAILABILITY

The datasets generated during this study have been deposited in Gene Expression Omnibus (GEO). Accession number will be provided upon publication. This paper does not report original code. Any additional information required to reanalyze the data reported in this paper is available from the lead contact upon request.

## ACKNOWLEDGEMENTS

This work was supported by NIGMS T32 GM008042 (2022) to M.T. and Keck Foundation Junior Faculty Grant #20231780 to V.A.A. We thank the members of the Arboleda Lab for their helpful comments and feedback on the manuscript.

## AUTHOR CONTRIBUTIONS

V.A.A. obtained funding for the project. M.T. and V.A.A. designed the overall project. M.T., B.C., E.L., and M.R. performed experiments. M.T. performed analysis. D.D. provided guidance on Wnt signaling experiments and provided reagents. B.R. maintains a registry through which individuals with IDDDFP were enrolled. M.T. wrote the manuscript with input from V.A.A.

## Supplemental Figures

**Figure S1.**
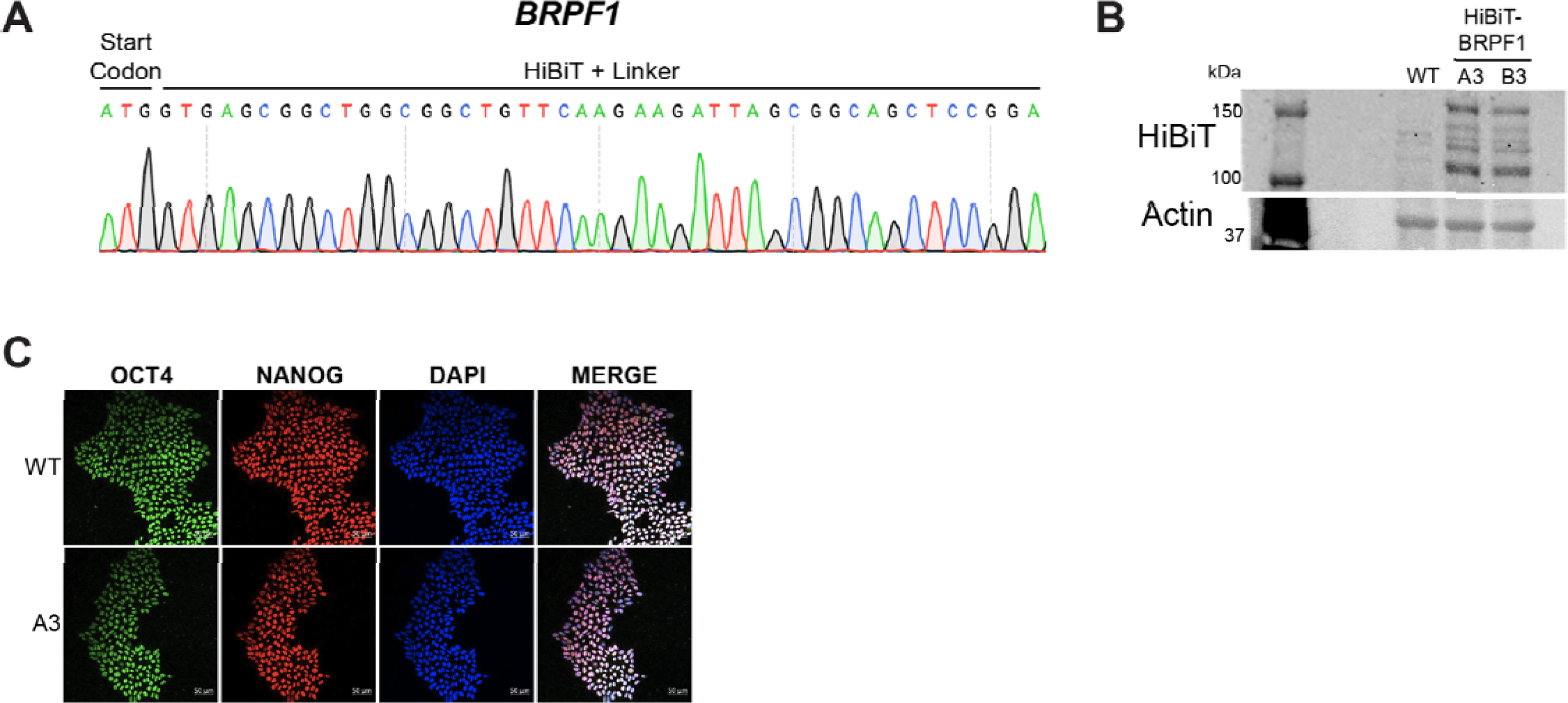
Validation of N-terminal HiBiT-BRPF1 cell lines. **(A)** Sanger sequencing trace of the PGP1 hiPSC clone A3 with an in-frame N-terminal HiBiT tag and linker. **(B)** Western blot of N-terminal HiBiT-BRPF1 clones A3 and B3 compared to the PGP1 WT cell line, which is HiBiT negative. Actin serves as a loading control. **(C)** Immunofluorescence staining for OCT4 and NANOG in the WT and A3 cell lines. Scale bar, 50 µm.

**Figure S2.**
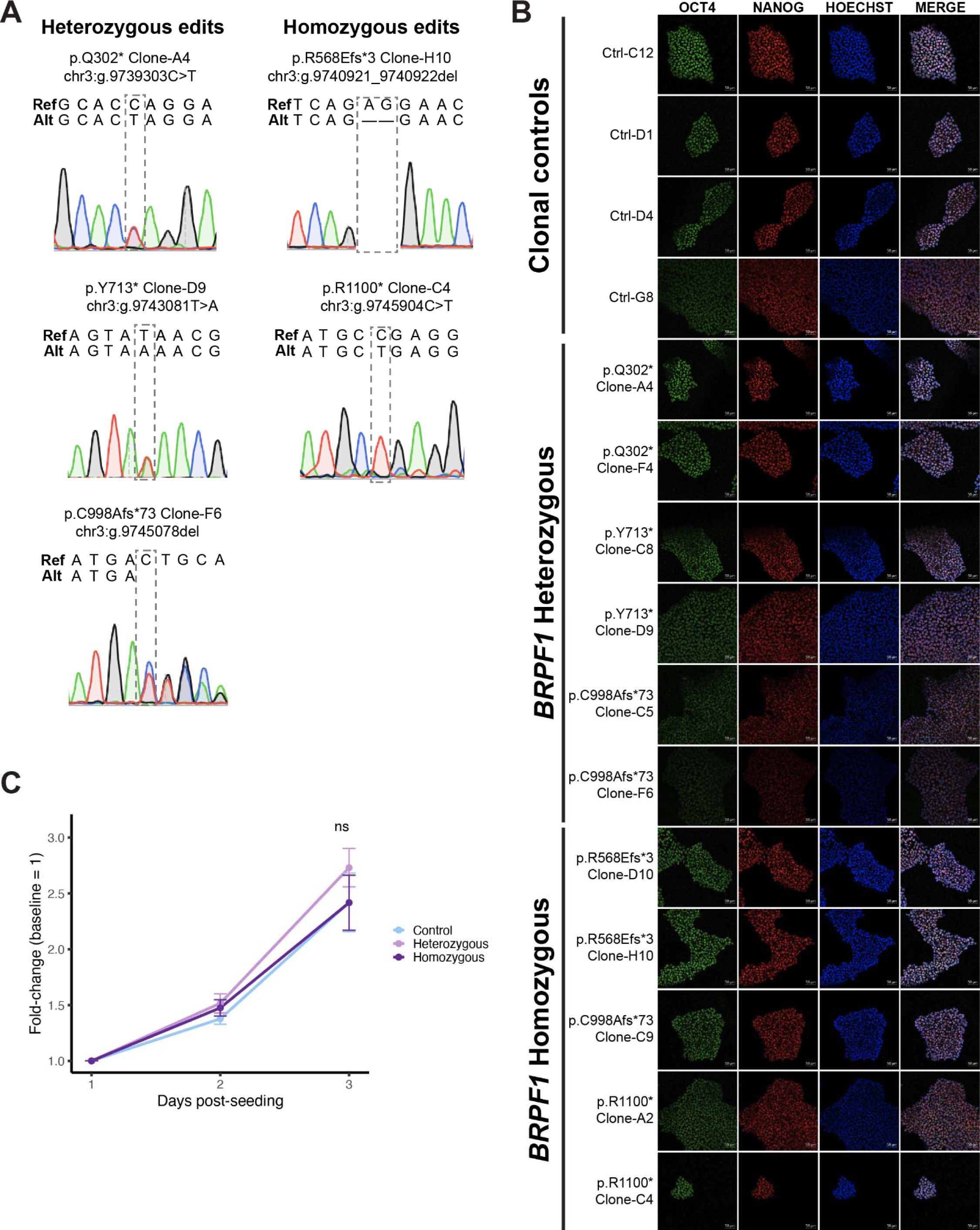
Validation of *BRPF1* variant HiBiT-BRPF1 hiPSC lines. **(A)** Sanger sequencing traces from validated single cell clones with pathogenic variants in *BRPF1* not shown in the main text. The edited nucleotide(s) are indicated in a grey dashed box. Genomic coordinates follow HGVS nomenclature on GRCh38, where chr3 refers to NC_000003.12. **(B)** Immunofluorescence images for all clones for the pluripotency markers OCT4 and NANOG. Nuclei were counterstained with Hoechst. Scale bar, 50 µm. The same representative panels are also shown in Figure 1D. **(C)** Cell growth over three days was assessed through CellTiter-Glo in control (n=6), heterozygous (n=6), and homozygous (n=5) hiPSC lines. Luminescence values were background subtracted and normalized to Day 1 for each cell line. Cell growth was comparable across genotypes at Day 3 (Kruskal-Wallis test, p = 0.66).

**Figure S3.**
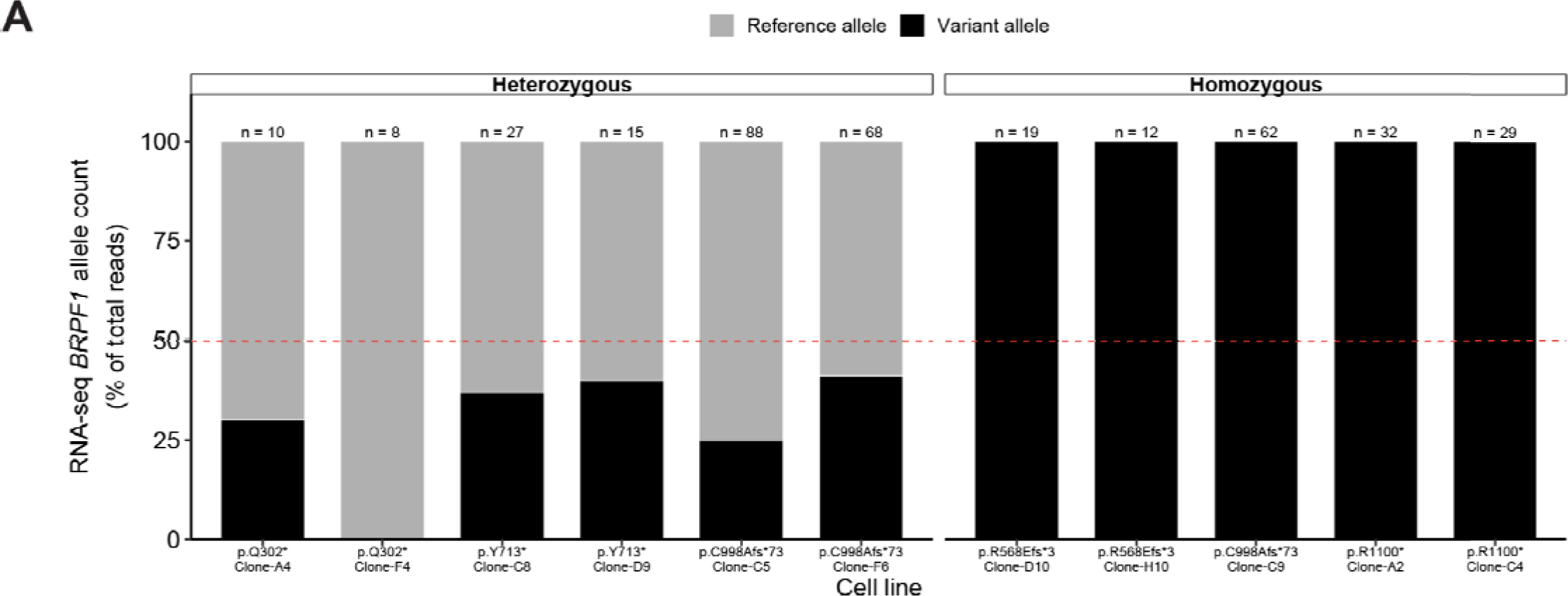
RNA-seq read counts at *BRPF1* variant sites. **(A)** RNA-seq percentage read counts for the *BRPF1* reference allele (grey) and variant allele (black) at each respective variant site for both heterozygous (n=6) and homozygous (n=5) cell lines. The red dashed line indicates the expected variant allele fraction of 50% assuming equal expression of both alleles in the heterozygous lines. The total number of reads overlapping the variant site is given above each bar.

**Figure S4.**
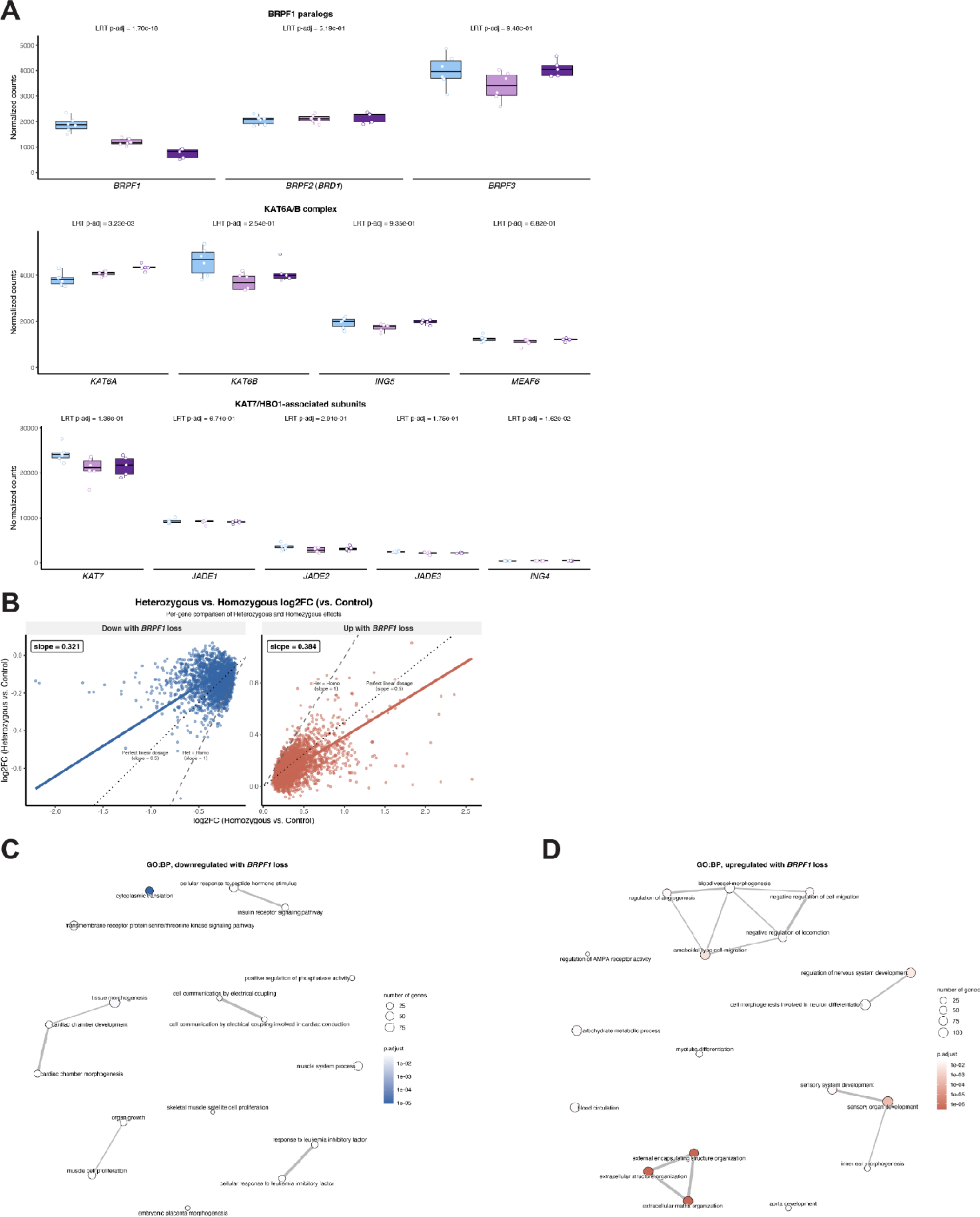
Supporting RNA-seq analyses. **(A)** Normalized RNA-seq read count box plots for cell lines grouped by *BRPF1* genotype for BRPF1 paralogs, KAT6A/B complex, and KAT7/HBO-1 associated subunits. P-adj values are derived from the DESeq2 likelihood ratio test (LRT) to assess dosage-dependent gene expression. **(B)** Per-gene fold-change comparison between heterozygous and homozygous genotypes. Points represent LRT DEGs (p-adj < 0.05; downregulated blue; upregulated red) plotted as shrunken pairwise log2FC for heterozygous vs. control and homozygous vs. control. Colored lines represent the fit to the data (downregulated slope = 0.32; upregulated slope = 0.38). The grey dashed reference line is slope = 1 (heterozygous and homozygous effects are equal). The black dotted reference line is slope = 0.5 (perfect linear dosage, with heterozygous effects half of the homozygous effect). **(C)** and **(D)** Enrichment maps depicting Gene Ontology (GO) biological process pathway terms for downregulated and upregulated differentially expressed genes, respectively. Select terms are labeled, with edges connecting terms with overlapping gene sets. Node size reflects gene count, and node color reflects the p-adj value.

**Figure S5.**
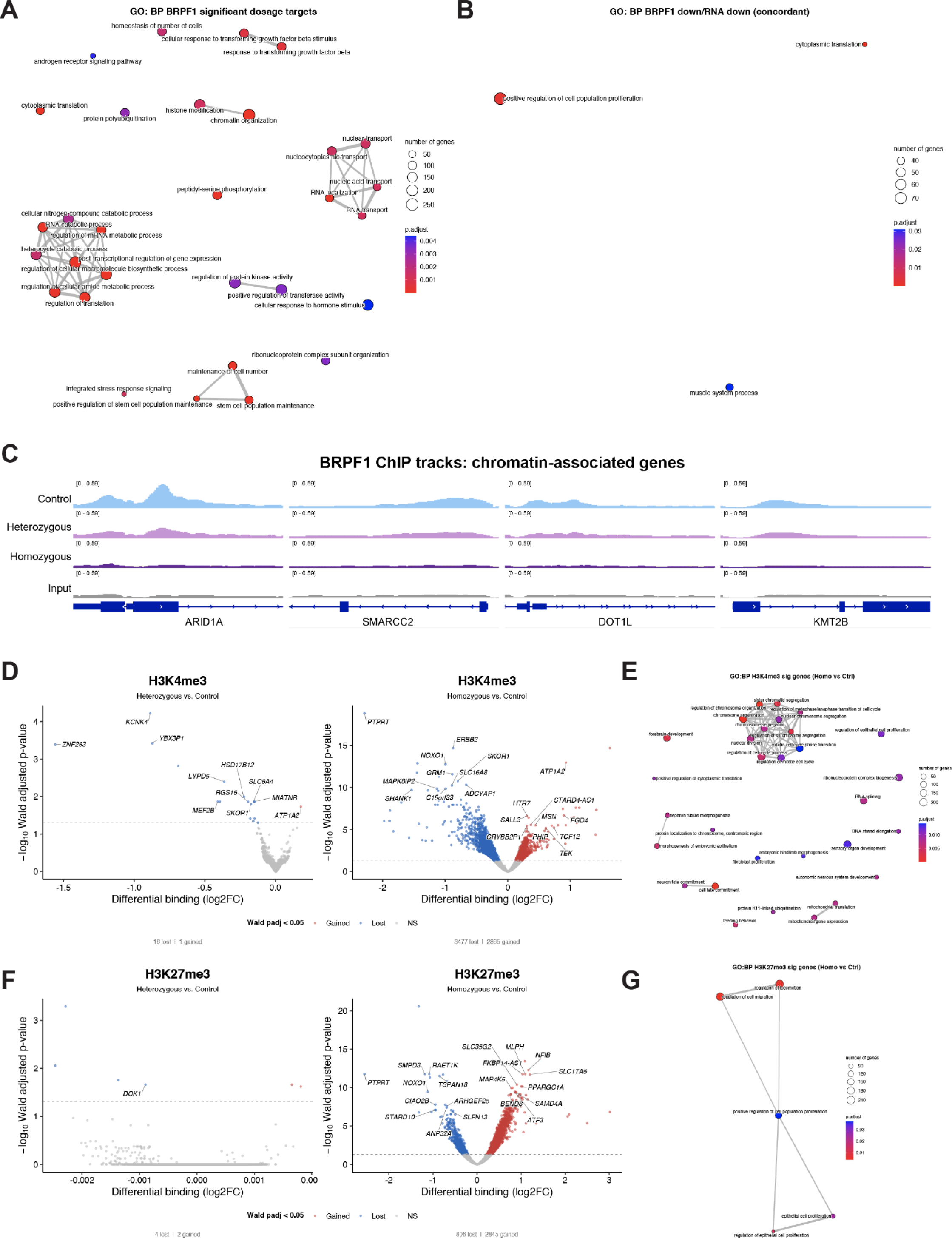
Chromatin landscape across *BRPF1* genotypes. **(A)** Enrichment map depicting Gene Ontology (GO) biological process pathway terms for genes with dosage-sensitive BRPF1 peaks at their promoters. Select terms are labeled, with edges connecting terms with overlapping gene sets. Node size reflects gene count, and node color reflects the p-adj value. **(B)** Enrichment map depicting GO biological process pathway terms for the genes identified in the BRPF1-down/RNA-down quadrant (n=878 of 891 tested), against a background of genes with a BRPF1 promoter peak that were also detected in RNA-seq. **(C)** BigWig coverage averaged per genotype at chromatin-associated genes (*ARID1A, SMARCC2, DOT1L, and KMT2B*) for BRPF1 ChIP-seq data. **(D)** Volcano plots of differential H3K4me3 peaks comparing heterozygous vs. control (left, 16 lost and 1 gained) and homozygous vs. control (right, 3477 lost and 2865 gained). **(E)** Enrichment map depicting Gene Ontology (GO) biological process pathway terms for genes with differential H3K4me3 peaks at their promoters (homozygous vs. control, p-adj<0.05), tested against a background of all genes with a H3K4me3 promoter peak. Select terms are labeled. **(F)** Volcano plots of differential H3K27me3 peaks comparing heterozygous vs. control (left, 4 lost and 2 gained) and homozygous vs. control (right, 806 lost and 2845 gained). **(G)** Enrichment map depicting Gene Ontology (GO) biological process pathway terms for genes with differential H3K27me3 peaks at their promoters (homozygous vs. control, p-adj<0.05), tested against a background of all genes with a H3K27me3 promoter peak. Select terms are labeled.

**Figure S6.**
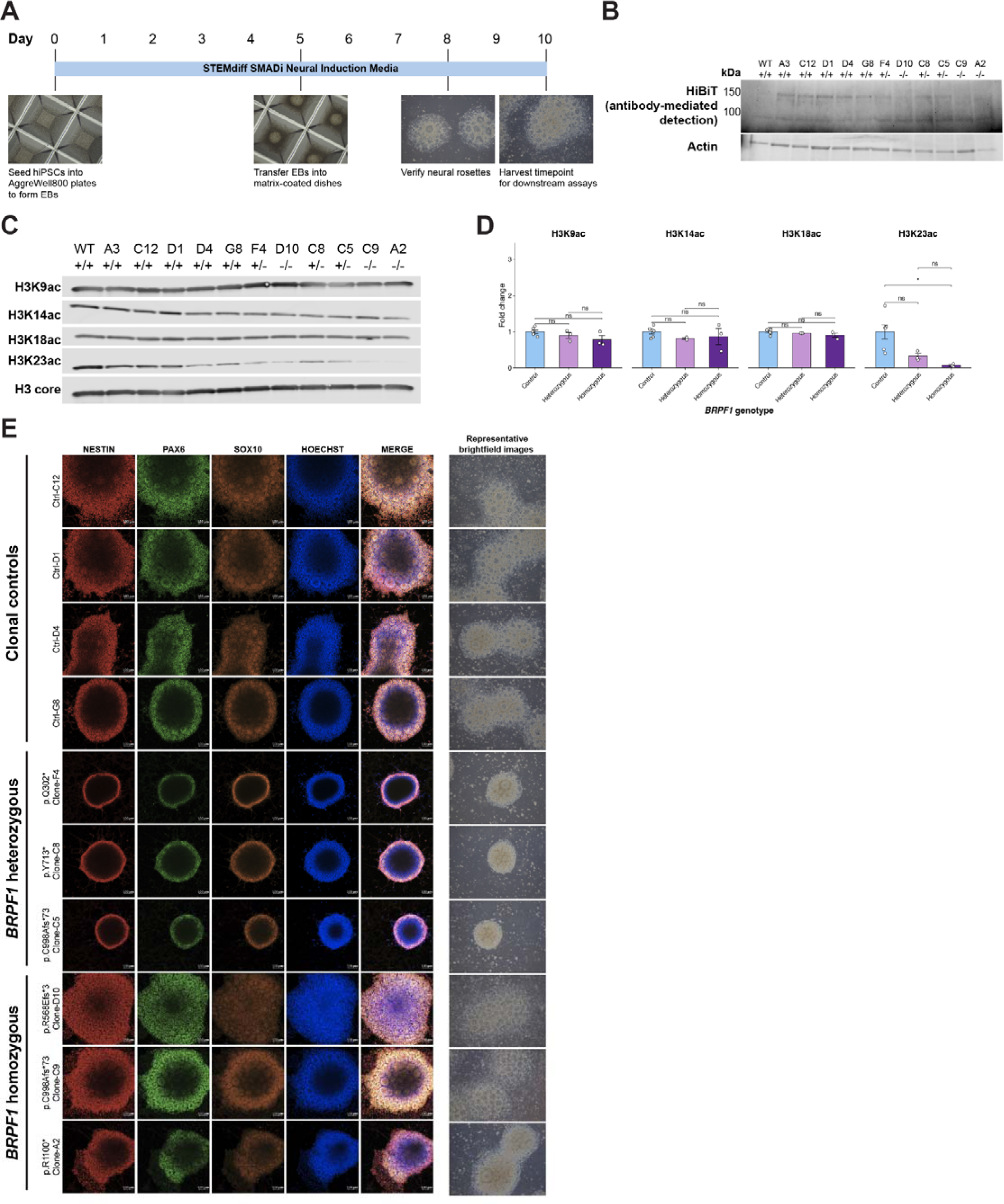
Validation of *BRPF1* loss and EB neural differentiation across genotypes. **(A)** Schematic of embryoid body (EB) neural induction experiment. Day 10 is the experimental endpoint, at which migration differences between genotypes are most apparent. **(B)** HiBiT-BRPF1 expression for parental, clonal control, and *BRPF1*-edited EB lines. The WT PGP1 line does not contain a HiBiT tag and serves as a negative control. Control lines (+/+, lanes 1-6): WT (PGP1 unedited), A3 (HiBiT-BRPF1 parental), and clonal controls C12, D1, D4, G8. Heterozygous lines (+/−; lanes 7, 9, and 10): F4 (p.Q302*), C8 (p.Y713*), and C5 (p.C998Afs*73). Homozygous lines (−/−; lanes 8, 11, and 12): D10 (p.R568Efs*3), C9 (p.C998Afs*73), and A2 (p.R1100*). Blot quantification not performed due to the low signal of HiBiT-BRPF1 in the EBs. **(C)** Histone H3 lysine 9, 14, 18, and 23 acetylation within control and *BRPF1-*variant EBs in histones. Lane identities are identical to (B). **(D)** Quantification of the western blot shown in (C), using each blot’s paired H3 loading control (n=6 control, n=3 heterozygous, and n=3 homozygous). Statistical comparisons were performed using one-way ANOVA with Tukey’s post-hoc test (H3K9ac: control vs. heterozygous, p=0.580; control vs. homozygous, p=0.133; heterozygous vs. homozygous, p=0.608. H3K14ac: control vs. heterozygous, p=0.445; control vs. homozygous, p=0.651; heterozygous vs. homozygous, p=0.947. H3K18ac: control vs. heterozygous, p=0.725; control vs. homozygous, p=0.209; heterozygous vs. homozygous, p=0.638. H3K23ac: control vs. heterozygous, p=0.0672; control vs. homozygous, p=0.0145; heterozygous vs. homozygous, p=0.679.) **(E)** Immunofluorescence staining and brightfield images for all clonal lines evaluated at Day 10 of induction. EBs were stained for Nestin, PAX6, and SOX10. Nuclei were counterstained with Hoechst. The Ctrl-D1, p.C998Afs*73 Clone-C5, and p.C998Afs*73 Clone-C9 immunofluorescence panels are also shown in Figure 5B. Scale bar, 100 µm. Brightfield images for each line are shown on the right. The p.C998Afs*73 Clone-C5 and Clone-C9 brightfield images are also shown in Figure 5A.

**Figure S7.**
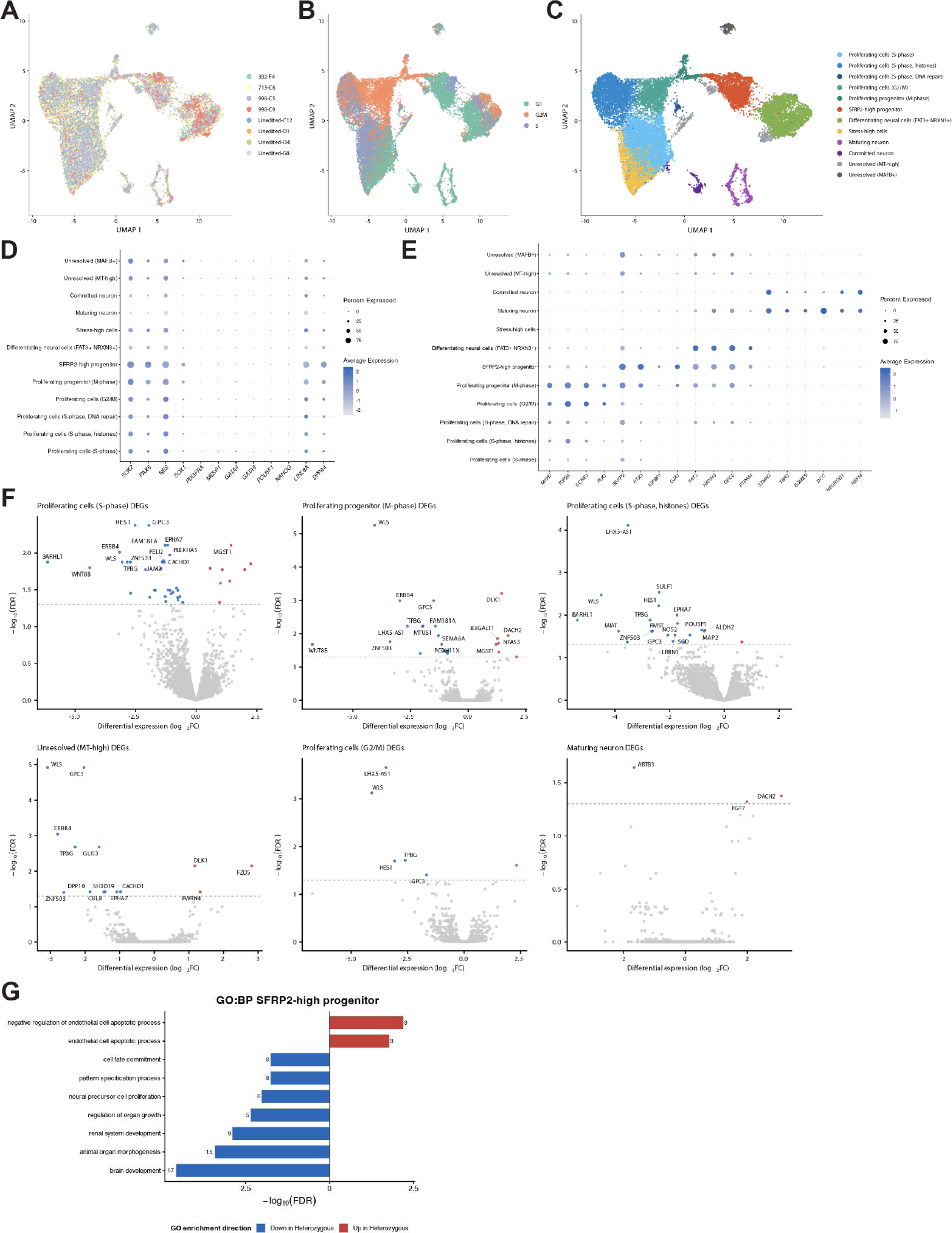
Cluster identity and cell-type specific differential expression. **(A)** UMAP projection colored by sample of origin. Cells from all eight lines are represented in the UMAP. n=4 controls (Ctrl-C12, Ctrl-D1, Ctrl-D4, Ctrl-G8), n=3 BRPF1 heterozygous (p.Q302* Clone-F4, p.Y713* Clone-C8, p.C998Afs*73 Clone-C5), and n=1 BRPF1 homozygous (p.C998Afs*73 Clone-C9). **(B)** UMAP projection colored by inferred cell cycle phase: G1, S, G2/M using Seurat’s CellCycleScoring module. **(C)** UMAP colored by annotated cell types. Cells were clustered on Harmony integrated principal components (resolution 0.5) and manually annotated using germ-layer, cell cycling, and neural markers. Twelve populations were resolved in this analysis. **(D)** Dot plot of pluripotency (*NANOG*, *LIN28A*, *DPPA4*, *POU5F1*), neural (*SOX2*, *PAX6*, *NES*, *SOX1*), mesodermal (*PDGFRA*, *MESP1*), and endodermal (*GATA4*, *GATA6*) markers across the twelve annotated clusters. Dot size represents the percentage of cells expressing the gene. Dot color represents the scaled average expression. **(E)** Dot plot of cell cycle, progenitor, and neuronal markers across the twelve clusters identified at resolution 0.5 and used to assign major cell type labels. **(F)** Volcano plots of pseudobulk differential expression for BRPF1 heterozygous vs. control cells in each cell type using edgeR’s quasi-likelihood F-test (n=4 control, n=3 heterozygous). Clusters with ≥30 cells per sample were kept. Blue, downregulated in heterozygous; red, upregulated. Gene labels show the top 15 DEGs ranked by FDR per cluster. DEG counts (down/up; genes tested): Proliferating cells (S-phase), 32/8 (10784); Proliferating progenitor (M-phase), 16/7 (8881); Proliferating cells (S-phase, histones), 20/1 (9419); Unresolved (MT-high), 11/3 (6575); Proliferating cells (G2/M), 5/1 (7821); Maturing neuron, 1/2 (10148). SFRP2-high progenitor is shown in Figure 5F. Differentiating neural cells (FAT3+ NRXN3+) and Stress-high cells were tested (13,444 and 7,313 genes respectively) but had no DEGs at FDR < 0.05. **(G)** GO:BP enrichment among SFRP2-high DEGs, computed separately for upregulated and downregulated genesets. Bars are colored by directionality: blue, enriched in downregulated DEGs; red, enriched in upregulated DEGs. Numbers at the ends of each bar indicate the count of DEGs driving each term.

**Figure S8.**
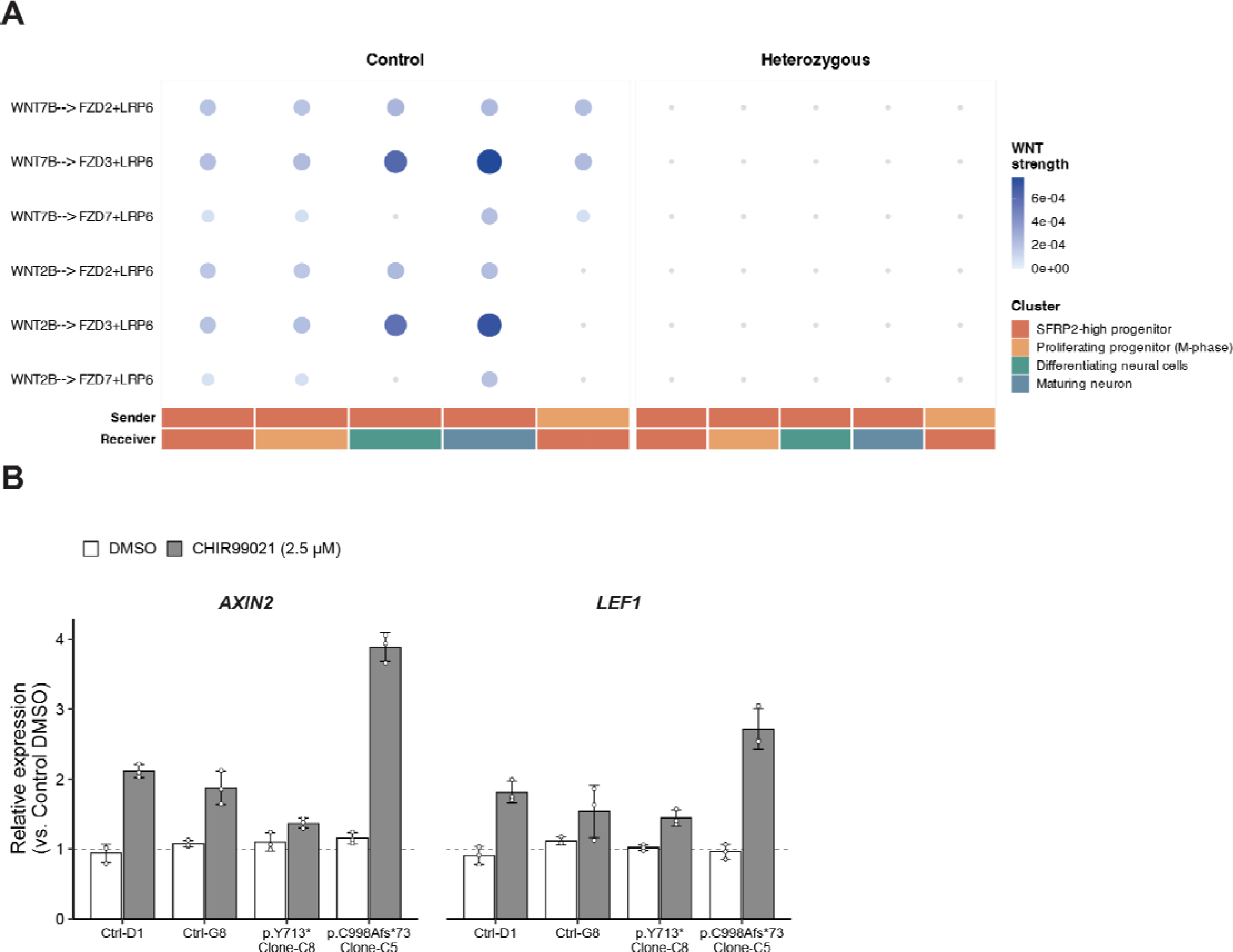
Inferred canonical Wnt ligand-receptor interactions and pharmacological Wnt pathway activation in embryoid bodies. **(A)** Ligand-receptor interaction strengths for six WNT pathway ligand-receptor pairs in control and heterozygous EBs. The sender-receiver cluster combinations are colored by cluster identity. Dot size and color intensity indicate CellChat interaction probability. Grey dots indicate no inferred interactions detected. **(B)** qPCR of *AXIN2* and *LEF1* in EBs treated with DMSO or CHIR99021 (2.5 µM) from n=2 control and n=2 heterozygous lines within one experiment. Expression was normalized to *ACTB* and is shown relative to the mean of the control DMSO samples. Bars show mean ± SD of technical triplicates (points).

## Supplemental Table Legends

**Table S1. BRPF1 hiPSC line panel used for multi-omics assays.** BRPF1 variant, genotype, and assays each line was used for are listed.

**Table S2. BRPF1 dosage-sensitive differentially expressed genes in hiPSCs.** The log2FC represents the change in expression per additional pathogenic *BRPF1* allele. Negative values indicate decreased gene expression with loss of *BRPF1*.

**Table S3. BRPF1 dosage-sensitive ChIP-seq peaks in hiPSCs.** The log2FC represents the change in BRPF1 binding associated with each additional pathogenic *BRPF1* allele. Negative values indicate decreased BRPF1 binding with *BRPF1* loss.

**Table S4. Integration of BRPF1 RNA-seq and ChIP-seq in hiPSCs.** Genes significant in both dosage models are grouped into quadrants by the sign of the log2FC within each dataset.

**Table S5. Pseudobulk differentially expressed genes by cell population in embryoid bodies.** Negative log2FC indicates lower expression in the heterozygous lines. Testing was restricted to clusters with at least 30 cells per sample.

**Table S6. CellChat inferred signaling analysis in embryoid bodies.** Interaction strength is listed per genotype for all 42 detected pathway families.

